# Nonlinear Scaling of Functional Properties in Designable Brain Organoid Networks

**DOI:** 10.64898/2026.12.11.773230

**Authors:** Tomoya Duenki, Antonios Apostolopoulos, Tjitse van der Molen, Tal Sharf, Sou Nobukawa, Yoshiho Ikeuchi

## Abstract

The brain’s remarkable functional complexity arises from recurring neural circuit elements that are organized and interconnected across multiple scales. Understanding how these recurring elements collectively give rise to sophisticated network behavior requires experimental systems in which network architecture can be precisely controlled. Here, we develop a microfluidic high-density microelectrode array (HD-MEA) platform that enables the construction of designable brain organoid networks with defined connectivity and programmable topology. Using guided axonal connections, we generated networks of up to 18 interconnected organoids and systematically varied network scale and architecture. Increasing network size expanded the repertoire of coordinated activity approximately exponentially, while preserving reproducible local and network-wide organization. Network topology further shaped synchronization and activity propagation, with nodes exhibiting distinct functional roles according to their position and connectivity. Moreover, modular connectivity enabled consistent and spatially distinct responses to stimulation, enhancing the separability of stimulation-site representations across network modules. Simultaneous stimulation at multiple sites revealed nonlinear integration of convergent inputs, and a small subpopulation of superadditive units contributed substantially to the discrimination of input combinations. Thus, engineering inter-organoid connectivity could pave the way toward programmable neural dynamics in human neural systems in vitro.

## 1 Introduction

Three-dimensional (3D) neural tissues, such as organoids derived from human induced pluripotent stem cells (hiPSCs) have emerged as powerful models for investigating human brain development, neural circuit formation, and neurological disease *in vitro*. Brain organoids can recapitulate many aspects of human brain cytoarchitecture, progenitor diversity, neuronal subtype specification, and synaptic maturation^[1–3]^. Importantly, they exhibit spontaneous electrical activity and oscillatory patterns reminiscent of human brain development, offering unique opportunities to investigate human-specific neural processes^[4–7]^. During development, neural circuits are thought to establish reliable local circuits of activity within small, synchronized networks before becoming integrated into larger, distributed systems as long-range connections mature between such circuits^[8]^. This progressive increase in connectivity provides a structural basis for coordinating activity across space and expanding the interactions between distributed neural circuits, highlighting the importance of modular long-range connectivity in shaping large-scale brain dynamics^[9–11]^.

Recent developments have greatly advanced the versatility of organoid-based systems. Directed differentiation protocols allow the generation of region-specific organoids, such as cortical, hippocampal, thalamic, midbrain, and hypothalamic models^[12–14]^, enabling greater control over differentiation and more faithful recapitulation of distinct brain regions. In parallel, the fusion of distinct region-specific organoids into “assembloids” has emerged as a powerful strategy to model inter-regional circuits and interactions. For example, cortical–subpallial assembloids have been used to reproduce the tangential migration of GABAergic interneurons into cortical tissues^[15]^, cortico-thalamic assembloids have been employed to study reciprocal connectivity^[12]^, and cortico-spinal assembloids have provided platforms to investigate motor circuit assembly^[16]^. More recently, assembloids have been leveraged for disease modelling, including interneuron migration deficits in Timothy syndrome^[15]^ and altered cortico-striatal interactions in autism spectrum disorders^[17]^. These advances highlight the potential of combining multiple organoids to capture higher-order circuit dynamics that arise from the interactions between specialized brain regions.

Despite this progress, current organoid models remain limited in their ability to investigate distributed connectivity and large-scale neural dynamics. Individual organoids are inherently restricted to local circuit activity, and while assembloids extend this organization by combining multiple regions, they provide limited control over network geometry and connection topology^[16]^.

Network topology is a fundamental determinant of neural function, with connection density, node degree, hub formation, and modular organization influencing synchronization, activity propagation, and information processing^[10,18,19]^. Network scale may further shape these properties by increasing the number of interactions and propagation pathways, potentially expanding the diversity of coordinated activity states^[18,20]^. It is also important to determine how local activity patterns combine across networks. Cortical activity has been proposed to involve reproducible local activity motifs, or “packets”^[21]^, which can propagate across networks at multiple spatial scales^[22]^. Such organization may support diverse yet structured activity patterns while retaining reproducible features across repeated inputs^[21,23]^. Understanding these effects requires experimental systems that independently manipulate network scale and topology while preserving a common biological substrate.

To address this challenge, microfluidic approaches have been developed to guide axonal growth from organoids through microchannels. These studies demonstrated the construction of bundled axonal structure to generate motor nerve organoids^[24]^ or to connect a pair of organoids with long-range axonal connections^[25,26]^, providing a method to control connectivity between local circuits while preserving the intrinsic organization of each organoid. Such networks exhibit complex activity patterns and synchrony between the connected organoids^[25]^. More recent work has begun to expand organoid systems toward larger interconnected networks^[27,28]^. However, it remains unclear how network properties and coordinated activity change with scale, whether these changes follow systematic scaling relationships, and how connectivity architecture determines the propagation and processing of distributed activity. Addressing these questions requires experimental platforms that combine controlled network construction with high-resolution, network-wide functional measurements.

Such an approach is particularly relevant to the modular organization of the cerebral cortex, where recurring neural circuit elements form functional units whose interactions contribute to higher-order neural functions^[29]^. This organization extends across multiple spatial scales in the human brain, with the cerebral cortex alone comprising 180 anatomically and functionally distinct areas per hemisphere identified through the Human Connectome Project^[30]^. These interconnected networks could more closely model large-scale inter-regional communication underlying cognition and provide new avenues for investigating connectivity-related disorders such as epilepsy, schizophrenia, and autism. Beyond modelling brain development and disease, engineered neural networks may provide a platform for biological information processing. Studies using neuronal cultures and organoids have demonstrated classification, adaptive learning, and closed-loop interactions with digital or robotic systems^[31–36]^, suggesting that biological neural networks can support fundamental building blocks for basic learning and information processing^[37–39]^. In the brain, neurons act as integrators and coincidence detectors of convergent inputs, combining them nonlinearly such that responses to combined inputs deviate from the sum of individual responses^[40]^. This nonlinear integration enables neurons to respond selectively to specific input combinations and is thought to underlie key brain functions such as feature binding and multisensory integration. However, it remains unknown whether such integration emerges in cultured neural networks and, if so, how distinct populations of neurons contribute to discriminating among combinations of convergent inputs.

Here, we present a microfluidic HD-MEA platform for constructing designable brain organoid networks with defined connectivity and programmable topology. Using networks of up to 18 interconnected organoids, we investigate how connectivity scale and topology shape functional organization, neural dynamics and stimulus-evoked activity. We show that increasing network scale expands the repertoire of coordinated activity patterns, while topology shapes synchronization and activity propagation. We further demonstrate that network architecture shapes how spatial information is represented in responses to external stimulation. Moreover, simultaneous stimulation on pairs of locations reveals nonlinear integration of convergent inputs, with a small subpopulation of superadditive units contributing substantially to the discrimination of input combinations. Together, these findings establish designable brain organoid networks as an experimental platform for dissecting how connectivity shapes behavior of human neural systems *in vitro*.

## 2 Results

### 2.1 Microwell-Based Generation of Small Brain Organoids

Small spheroids containing ∼500 cells each were generated in bulk using microwell plates and differentiated into brain organoids for four weeks in spinning culture (Figure 1a, b). Initially measuring ∼180 µm in diameter, spheroids gradually grew in size to an average of ∼350 µm after 28 days (Figure 1b, c). Initially aggregated spheroids showed robust expression of pluripotency marker NANOG and after 4 weeks of differentiation, immunostaining revealed ventricle-like structures containing PAX6-positive neural progenitor cells alongside expression of the neural stem cell marker Nestin (Figure 1d). The initial small aggregation size facilitated the development of single rosette organoids. After 8 weeks, neurons within the organoids exhibited robust expression of neuronal marker β-tubulin III, the somatodendritic marker MAP2 and the synaptic marker Synaptophysin (SYP), confirming neuronal maturation and network formation within the organoid (Figure 1d). Gene expression analysis at week 8 and 12 confirmed progressive neural maturation of the organoids (Figure 1e). Pluripotency markers (POU5F1, NANOG) were downregulated, whereas neural progenitor (PAX6, HOPX), neuronal (DCX, MAP2, MAPT), synaptic (SYN1, DLG4, SYP), and astrocytic (S100B, SPARCL1, AQP4) markers were upregulated over time. Increased expression of glutamatergic and GABAergic receptor genes, together with activity-dependent genes (NPAS4, FOS), further suggested the emergence of neuronal networks. These findings validate the expected developmental progression of the organoid model.

**Figure 1.**
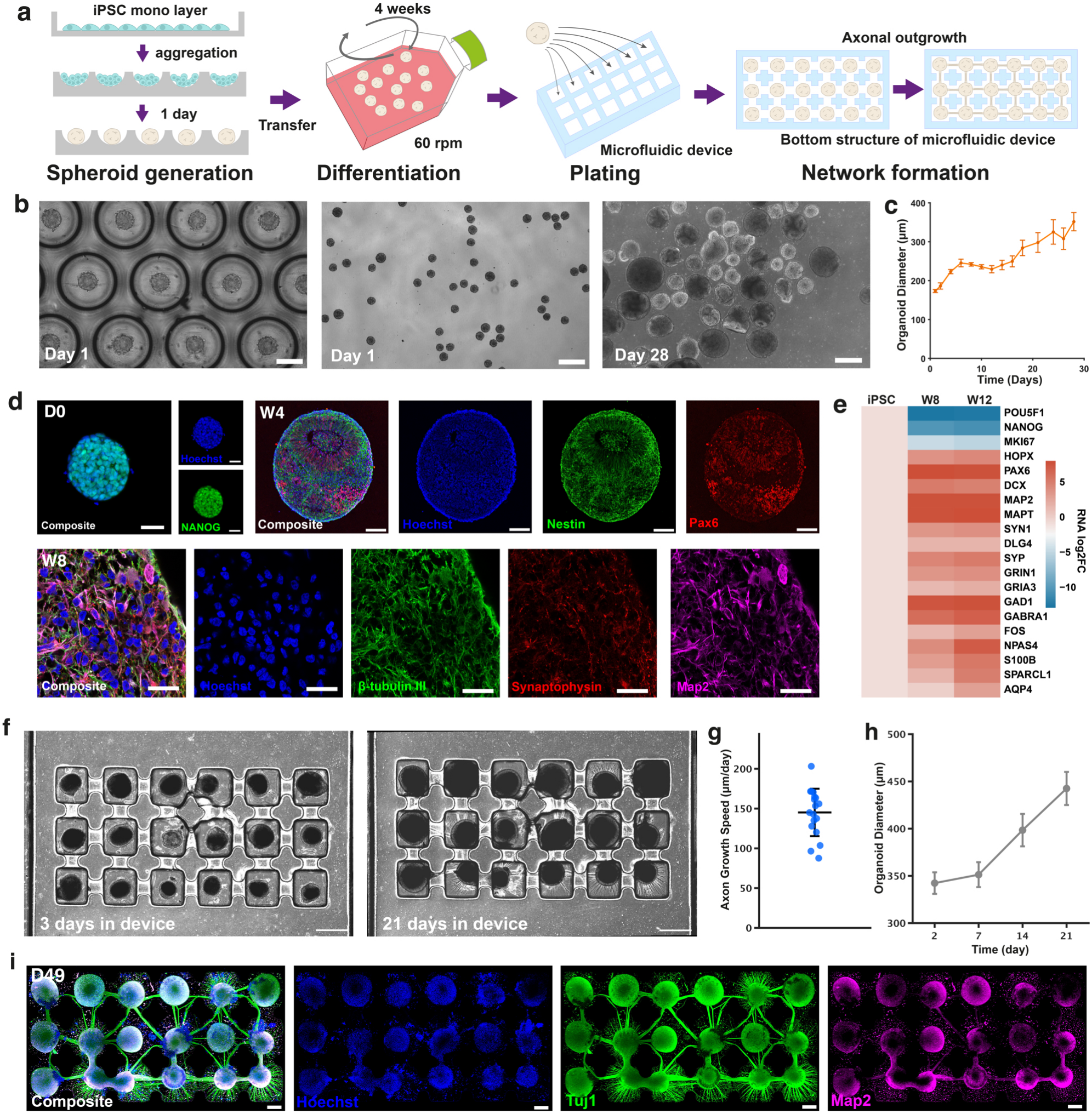
Scalable generation of single rosette organoids and network assembly using microfluidic device. **a**, Schematic of organoid generation and network formation in microfluidic devices. **b**, Brightfield images of aggregated spheroids after 1 day and organoids after 28 days of differentiation. Scale bar: 200, 500 µm. **c**, Quantification of organoid diameter over time. Data represent mean ± SEM (n > 23 organoids for all days). **d**, Representative immunocytochemistry images of organoids at day 0, 4 weeks and 8 weeks in culture show progressive differentiation towards neuronal tissue. Scale bars: D0, W4: 100 µm, W8: 25 µm. **e**, Gene expression profile comparison of hiPSC and organoids after 8 and 12 weeks of differentiation. **f**, Brightfield image of organoids before and after network formation in microfluidic device. 500 µm. **g**, Average axon growth speed and **h** time course analysis of organoid diameter within the microfluidic device. Data represent mean ± SD (n = 18 organoids). **i**, Immunostaining of networked organoids after 3 weeks in the microfluidic device. Scale bar: 250 µm.

### 2.2 Microfluidic Assembly of Organoid Networks

To establish spatially controlled connections between multiple organoids, we developed a microfluidic device. A master mold containing 18 chambers interconnected by channels was designed and 3D printed, and the PDMS-based microfluidic device was subsequently molded from it closely matching the intended chamber and channel dimensions (Figure S1a-d). Organoids were seeded into individual chambers of the microfluidic device, where they attached to the substrate and began extending axons radially at a rate of ∼150 µm per day (Figure 1f, g). Due to the physical constraints of the device, axon growth was guided through the channels connecting adjacent chambers. Within 2 weeks, axons reached neighboring organoids and formed axon bundles, establishing reciprocal inter-organoid connection. Concurrently, organoids increased in size, reflecting their viability and healthy growth within the device (Figure 1h). Immunofluorescence imaging further confirmed both the neuronal identity of the organoids and the structural organization of the resulting connected networks (Figure 1i).

### 2.3 Inter-Organoid Connectivity Shapes Functional Network Architecture

The dimension of the microfluidic device was designed to match the sensing area of the HD-MEA, enabling the formation of an 18 connected organoid network on the electrode array (Figure 2a). Scanning the electrode area revealed higher noise level in the electrodes that were directly in contact with the attached microfluidic device, highlighting the interface of the device with the HD-MEA (Figure 2b, S1e). Detected spike amplitudes were mapped across the array to further visualize active regions and pinpointed organoids interfacing the electrodes (Figure 2b). Synchronized burst activity across organoids became detectable as early as the second week of culture on the chip (Figure 2c). Consistent with this observation, correlation analysis of spike sorted units revealed a gradual increase in synchronization between organoids over time (Figure 2d).

**Figure 2.**
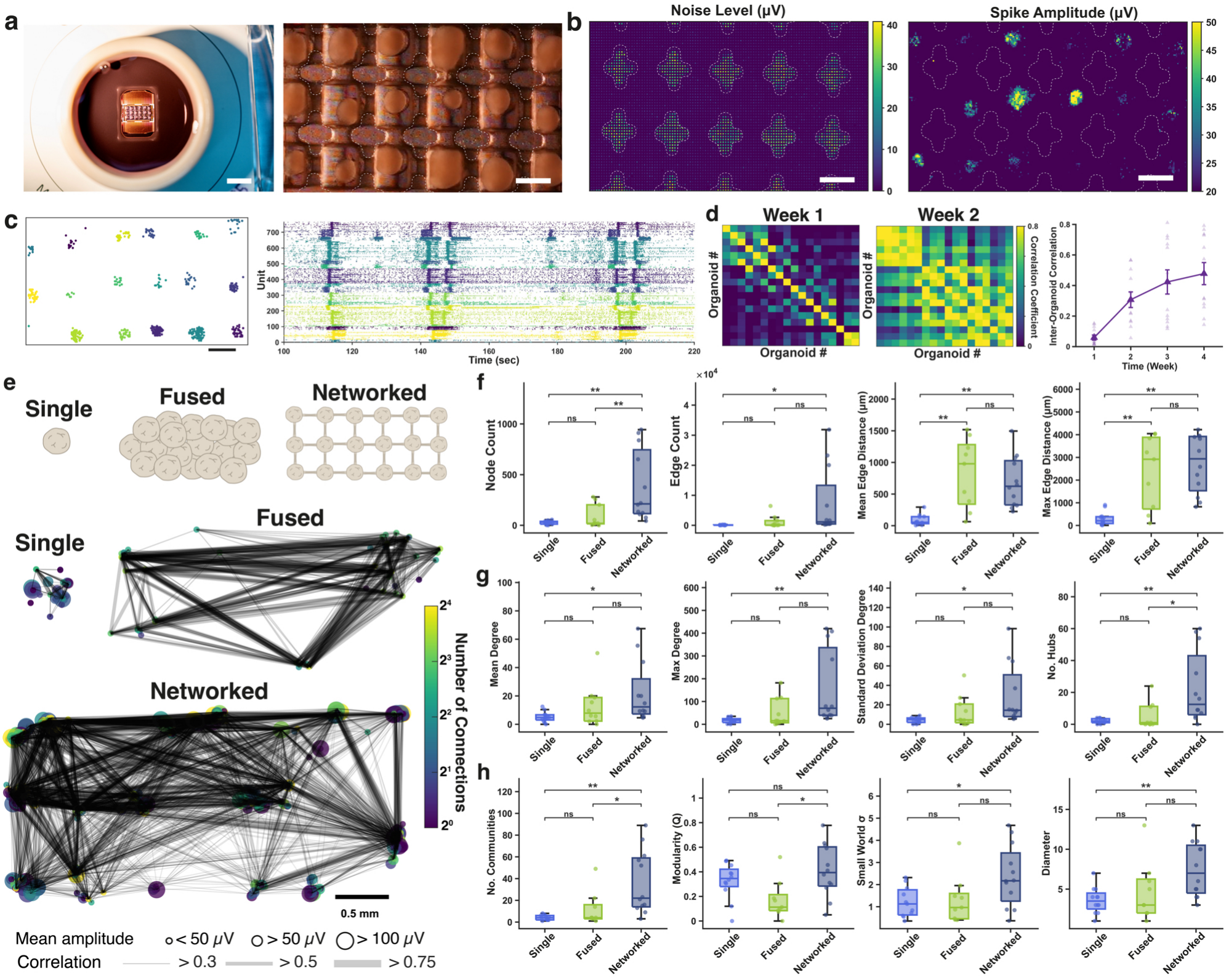
Networked organoids establish complex functional network organization. **a**, Image of organoids plated in the microfluidic device on HD-MEA. Scale bar: 2 mm and 0.5 mm. **b**, Representative map of noise level detected in each electrode and map of detected spike amplitudes on a chip map after 1 week of plating. Scale bar: 0.5 mm. **c**, Spike sorted units on HD-MEA and raster plot from a recording after 2 weeks on the HD-MEA with each color corresponding to an organoid. Scale bar: 0.5 mm. **d**, Correlation matrix of connected organoids after 1 and 2 weeks in the chip and time course quantification of mean correlation between organoids. Data represent mean ± SD (n = 12 networks). **e**, Representative functional connectivity map of single, fused and networked organoids after 4 weeks on the HD-MEA. **f**, Networked organoids contained significantly greater number of nodes (**p = 0.0006, 0.0072) and edges (*p = 0.0274) and mean (**p = 0.0014, 0.0003) and longest (**p = 3.7e-05, 0.0008) edge distances were found in networked. **g**, Mean (*p = 0.0203) and maximum degree (**p = 0.0045) was increased in networked organoids as well as their standard deviation (*p = 0.0105), resulting in a greater number of detected hub nodes (**p = 0.0037, *p = 0.027). **h,** Number of communities (*p = 0.0296, 0.0194), modularity (*p = 0.0286), small worldness (*p = 0.0253) and diameter had higher values in networked organoids (**p = 0.006, *p = 0.0397). Box plots show interquartile range with bars demonstrating 1.5x interquartile range, and the line marks the median. (n = 13 single organoids, n = 10 fused organoids, and n = 12 networked organoids for 3 hiPS cell lines), one-way ANOVA with Tukey’s multiple comparison test.

To evaluate the contribution of inter-organoid axonal connectivity, three different networks were compared after 4 weeks of culture on the HD-MEA. Single organoids, fused organoids (18 organoids fused into a single tissue without guided inter-organoid axons), and the 18 networked organoids. To assess functional connectivity across the networks, connectivity maps were generated using the Spike Time Tiling Coefficient (STTC) of spike sorted units. Graph theory metrics were subsequently calculated from the resulting networks (Figure 2e). Single organoids formed compact, locally clustered networks, whereas fused and networked organoids developed functional networks spanning progressively larger areas of the HD-MEA. Networked organoids contained significantly more nodes and edges than single organoids, together with longer mean and maximum edge distances, reflecting more extensive spatially distributed connectivity (Figure 2f). At the node level, networked organoids exhibited higher mean and maximum degree and greater variability in degree, indicating increased heterogeneity in neuronal connectivity and the emergence of highly connected hub neurons (Figure 2g). This increased connectivity was accompanied by changes in higher-order network organization, with networked organoids exhibiting larger network diameter, greater small-worldness, a greater number of functional communities compared to single organoids and higher modularity compared to the fused configuration (Figure 2h).

Taken together, networked tissues gave rise to a distinct functional network topology with greater spatial extent, more heterogenous node connectivity, and richer modular structure, which was not explained by tissue mass.

### 2.4 Organoid Networks Exhibit Diverse, Reproducible Activity Patterns

We next compared network dynamics across organoid configurations. After 4 weeks of culture on the HD-MEA, all conditions exhibited robust coordinated bursting activity (Figure 3a, b). Networked organoids showed higher network firing rates and larger burst peaks, consistent with the greater number of detected neuronal units (Figure 3c). They also displayed significantly more frequent bursting compared to both groups and a higher inter-burst interval coefficient of variation compared to single organoids, indicating increased temporal variability in burst occurrence (Figure 3d). Single and fused organoids generated highly similar burst events, characterized by consistent burst sizes and waveform profiles. In contrast, networked organoids exhibited a broader distribution of burst sizes and more diverse burst morphologies, reflected by an increased burst size coefficient of variation and lower burst-to-burst correlations across recordings (Figure 3e). To further examine the organization of activity sequences across bursts, we quantified reproducible backbone firing sequences^[6]^. Backbone sequences were detected across all organoid configurations, and sequence reliability did not differ significantly between configurations, although networked organoids showed a modest reduction (Figure 3f, g).

**Figure 3.**
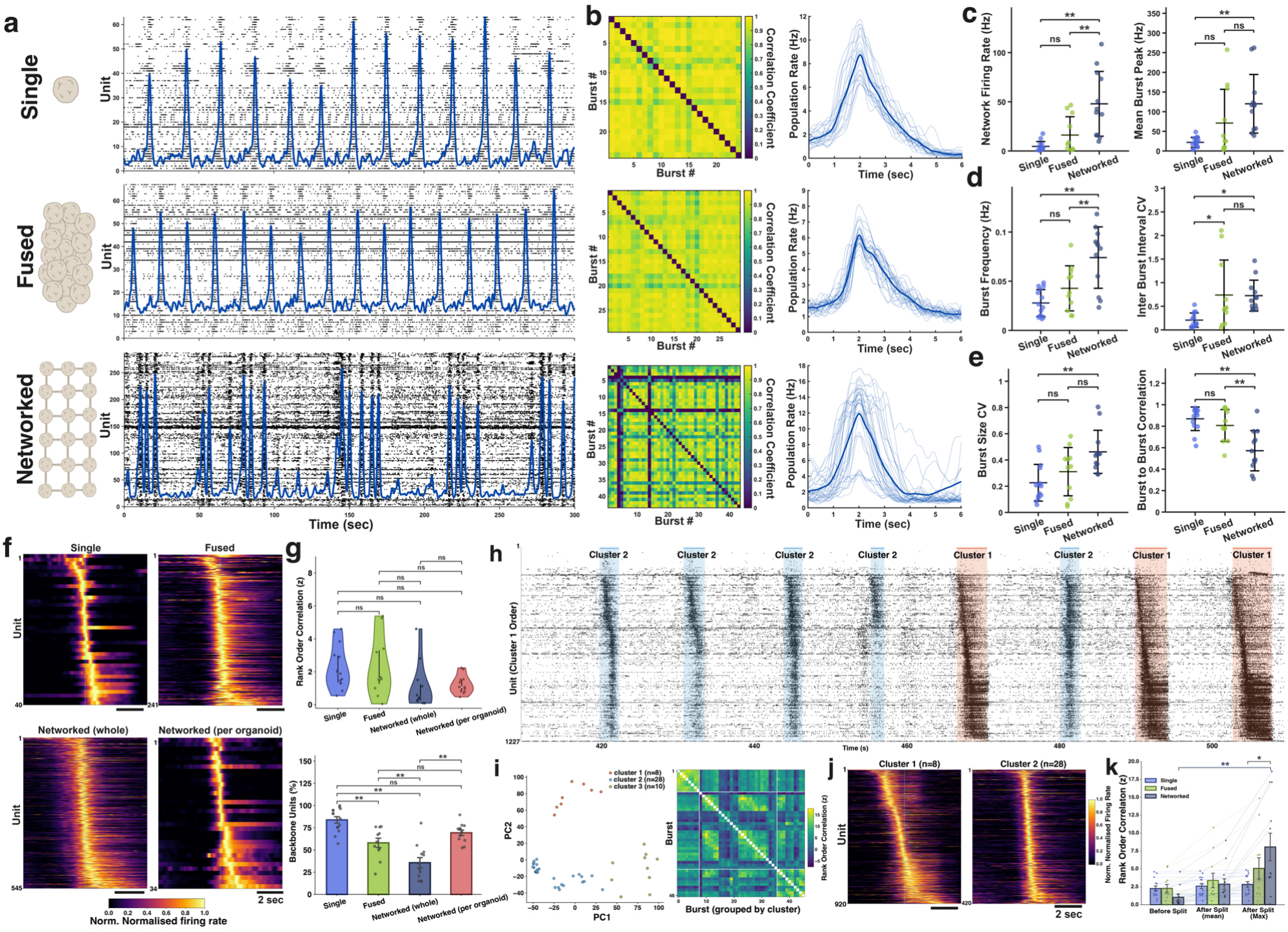
Network connectivity enriches neural activity and preserves reproducible activity sequences. **a**, Representative raster plots and corresponding population firing-rate traces of single, fused, and networked organoids. **b**, Burst-to-burst correlation matrices and average population burst profiles across the three conditions. **c**, Networked organoids exhibited higher network firing rates (**p = 3.483e-5, 0.0033) and burst peak firing rates (**p = 0.0011), as well as **d** higher burst frequency (**p = 4.465e-5, 0.0078) and greater inter-burst interval variability (*p = 0.0165, 0.0167). **e**, Networked organoids further showed greater burst-size variability (**p = 0.0021) and lower burst-to-burst correlation of population activity (*p = 4.342e-5, 0.0018). **f**, Representative backbone firing sequences in single, fused, and networked organoids, including sequences from individual organoids within networked tissues. **g**, Backbone sequence reliability was comparable across conditions, whereas the fraction of participating backbone units was reduced in fused and networked organoids (**p = 9.3e-4, 3.4e-9, 6.9e-3, 2.1e-5). At the level of individual organoids within networked tissues, backbone participation was comparable to that observed in single organoids. **h**, Representative raster plot of a networked organoid, with units sorted according to their activation rank in burst cluster 1. **i**, Principal component analysis of binned firing-rate profiles from individual bursts and a heatmap of burst-to-burst rank-order correlations grouped according to burst clusters. **j**, Representative firing-rate sequences from burst clusters 1 and 2. **k**, Rank-order correlations between bursts increased significantly following clustering into distinct burst types (*p = 0.021, **p = 0.0007). Data represents mean ± SD (n = 14 single organoids, n = 10 fused organoids, and n = 12 networked organoids for 3 hiPS cell lines), one-way ANOVA with Tukey’s multiple comparison test among multiple groups and paired two-tailed t-test for paired comparisons. Data in violin plots represents median value.

Individual organoids within networked tissues also exhibited highly reliable backbone sequences, comparable to that observed in single and fused organoids. In contrast, the fraction of units consistently participating in backbone sequences was reduced in fused and networked organoids, whereas backbone participation of individual organoids of networked tissues remained similar to that of single organoids (Figure 3g). We next examined whether the greater variability of network-wide activity reflected the emergence of distinct activity patterns. Individual bursts in networked organoids occupied distinct areas of firing-rate state space and could be grouped into recurring burst types based on their firing-rate profiles (Figure 3h, i). Resulting burst types exhibited distinct but reliable firing-rate sequences (Figure 3j). Importantly, rank-order correlations increased significantly after grouping bursts according to their activity type only in networked organoids, confirming the presence of multiple distinct but highly reproducible sequence patterns rather than a single stereotyped network-wide sequence (Figure 3k).

Together, these findings indicate that networked organoids retain reliable sequential activity at the local level while supporting a broader repertoire of reproducible activity patterns across the network. Thus, increased network-wide variability reflects the flexible combination of reproducible local activity sequences into distinct, recurring patterns of network-wide activity, rather than a loss of organized activity.

### 2.5 Network Scaling Expands Structural and Functional Diversity

We next asked whether the structural and dynamical changes observed in networked organoids scaled progressively with network size. To address this, we generated connected networks containing 2, 3, 6, 12, or 18 organoids and compared their functional organization after 4 weeks on the HD-MEA (Figure 4a, S1e). Increasing the number of connected organoids was accompanied by progressive increases in the number of functional nodes and edges, edge distance, and maximum node degree (Figure 4b). Higher-order network features similarly changed with network size, including degree variability, the number of hub neurons and functional communities, and network diameter (Figure 4c). These findings reveal a systematic scaling of functional network structure as additional organoid modules were incorporated.

**Figure 4.**
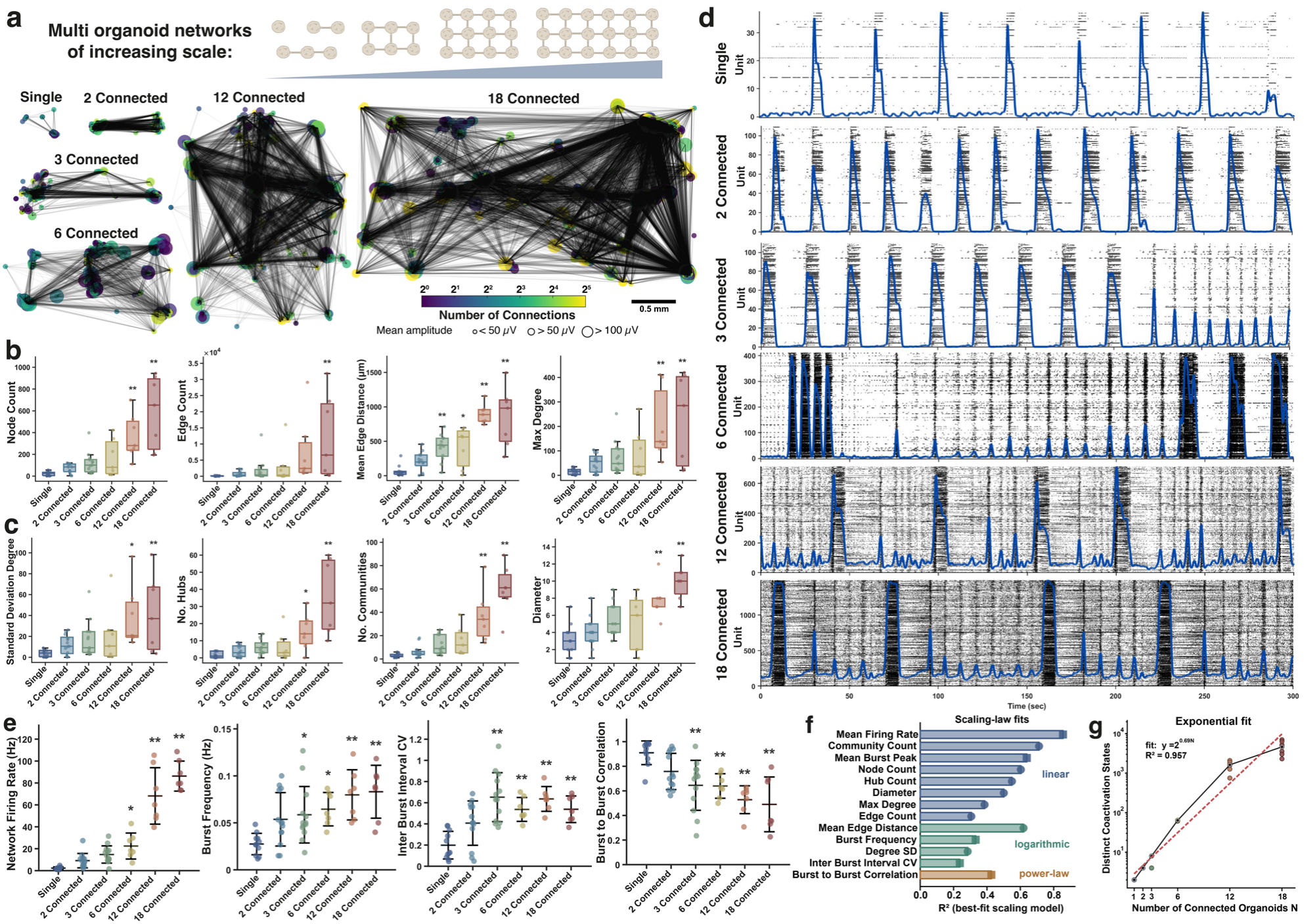
Progressive network scaling expands structural complexity and coordinated activity. **a**, Representative functional connectivity maps of organoid networks containing 2, 3, 6, 12, or 18 organoids after 4 weeks on the HD-MEA. **b**, Increasing network size was accompanied by increases in the number of nodes (**p = 0.0003, 6.11e-9) and edges (**p = 0.0026), edge distance (*p = 0.0219, **p = 0.0059, 5.01e-9, 2.06e-8), and max node degree (**p = 0.002, 0.0002). **c**, The standard deviation of node degree (*p = 0.0138, **p = 0.0055), number of hub neurons (*p = 0.0424, **p = 1.1e-8) and functional communities (**p = 1.1e-5, 9.07e-12), and network diameter (**p = 0.0006, 4.39e-7) increased with network size. **d**, Representative raster plots and corresponding population firing rates from networks containing different numbers of interconnected organoids. **e**, Network firing rate (*p = 0.0107, **p = 2.07e-8, 2.07e-8), burst frequency (*p = 0.0417, 0.0391, **p = 0.001, 0.0004), and interburst interval coefficient of variation (**p = 8.72e-7, 0.0027, 5.48e-5, 0.00254) increased with network size, whereas burst-to-burst correlation decreased. **f**, Scaling relationships between network parameters and connectivity scale. Bars indicate the coefficient of determination (R²) for the best-fitting linear, logarithmic, or power-law model. **g**, Number of distinct organoid co-activation states increases approximately exponentially with network size. Box plots show interquartile range with bars demonstrating 1.5x interquartile range, and the line marks the median. Data in dot plots represent mean ± SD (n = 11 for single, n = 13 for 2 and 3 connected, n = 7 for 6, 12 and 18 connected organoids for 2 hiPS cell lines), one-way ANOVA with Tukey’s multiple comparison test.

Network size was also associated with changes in population dynamics. Raster plots and population firing rates showed increasingly extensive and dynamic activity across network sizes (Figure 4d). Network firing rate and burst frequency increased, accompanied by greater temporal variability, and reduced burst-to-burst correlation (Figure 4e). Thus, larger networks exhibited not only greater population activity but also more temporally variable burst dynamics.

To characterize these scaling relationships, we fitted linear, logarithmic, and power-law models to the network and burst parameters across connectivity scales (Figure 4f, S2). Structural measures predominantly followed linear relationships, whereas several connectivity and dynamical measures, including mean edge distance and temporal variability, were better described by logarithmic relationships, indicating progressively smaller changes with increasing network size.

Finally, we asked whether increasing network size also expanded the diversity of coordinated activity states. Individual organoids in the network were classified as active or inactive in 50-ms time bins, and the number of distinct co-activation states was quantified across network sizes. The number of observed states increased approximately exponentially with the number of connected organoids, with a log₂-linear relationship between network size and the number of states (Figure 4g). Thus, each additional organoid substantially increased the number of distinguishable patterns of coordinated activity observed across the network, indicating that network size provides a means of expanding the repertoire of spontaneous activity patterns. Network expansion therefore systematically reshapes functional architecture and population dynamics, following distinct scaling regimes across different network properties.

### 2.6 Network Topology Shapes Synchronization and Burst Propagation

We next examined how activity propagated within and between individual modules, and how the architecture of the connections shaped that propagation. Different frequency bands were detected in the signal and delta-band activity propagated rapidly within individual organoids, accompanied by phase alignments, whereas propagation between interconnected organoids occurred with longer delays (Figure S3a–c). Mapping delta amplitudes across the electrode array further revealed delta wave propagation across the global network (Figure S3d). The engineered connections therefore support coordinated activity propagation across spatially separated modules, raising the question of how the arrangement of those connections governs how activity travels.

As the platform allows systematic control over connectivity architecture, we could address this question directly by varying network topology and node degree. Treating each organoid as a node, the 18-organoid grid configuration contains nodes with different degrees. Corner nodes have two neighbors, side nodes have three, and center nodes have four (Figure 5a). As a topological control, we constructed loop networks with 18 organoids (Figure S1e) in which every node has exactly two neighbors, independent of spatial position.

**Figure 5.**
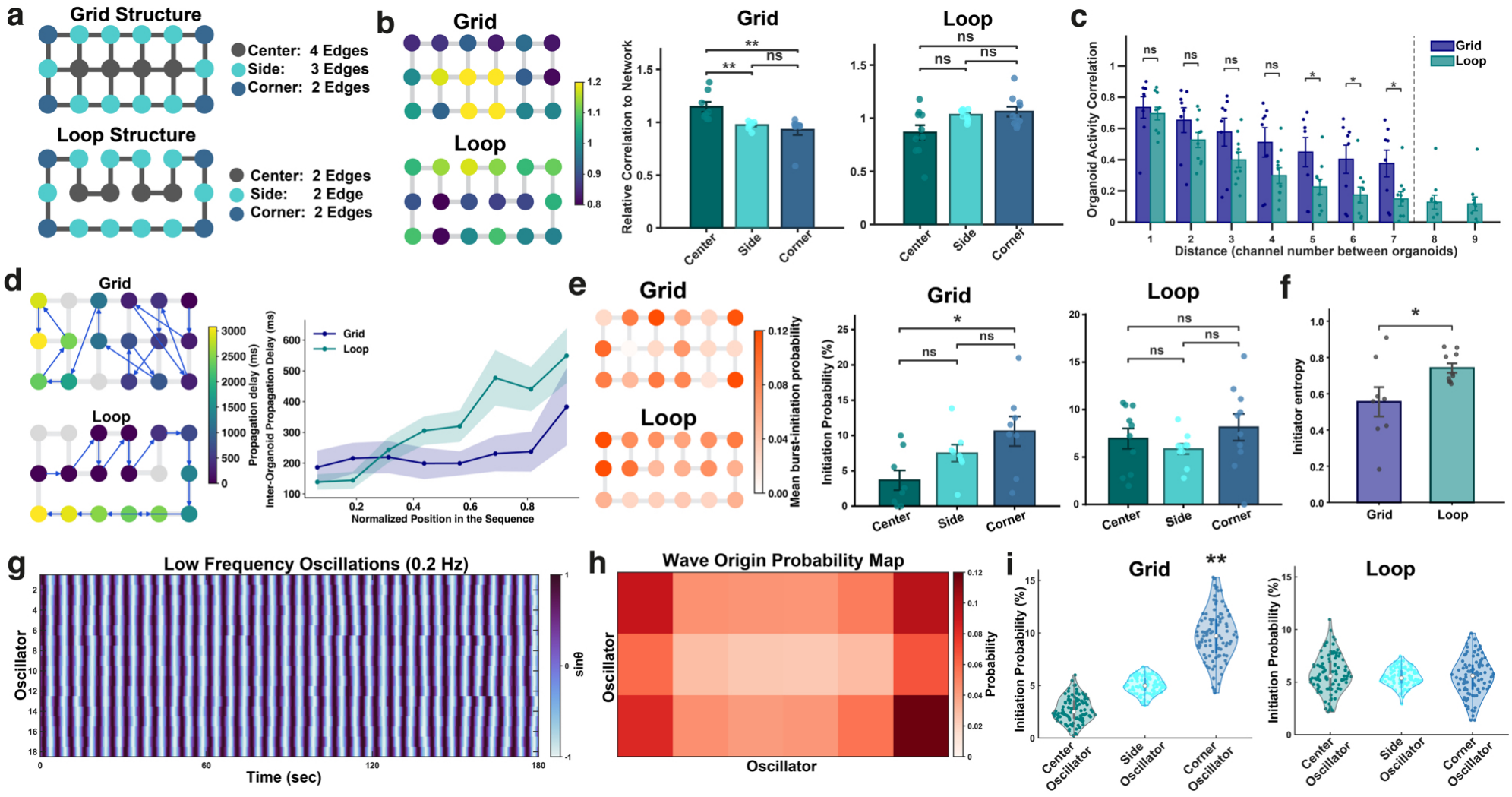
Structure–function relationships in engineered organoid networks. **a**, Schematic illustrating the spatially dependent node/organoid degree in Grid and Loop network architectures. In the Grid configuration, organoid positions contain different numbers of connections, whereas all nodes in the Loop configuration have the same degree. **b**, Relative synchronization of individual organoids with the overall network activity. Organoids located toward the center of Grid networks showed stronger synchronization with the network average, whereas no comparable positional dependence was observed in Loop networks (**p = 0.0053, 6.91e-04). **c**, Inter-organoid correlation as a function of spatial distance. Correlation strength decreased with increasing distance, with a steeper decline observed in Loop networks (*p = 0.04, 0.033, 0.025). **d**, Representative propagation of network-wide bursts and the corresponding mean temporal delay across the propagation sequence. **e**, Burst initiation probability for individual nodes in Grid and Loop networks (*p = 0.0194). **f**, Quantification of burst initiation entropy in Grid and Loop networks (*p = 0.029). **g**, Representative simulation of 18 coupled Kuramoto oscillators arranged in a Grid configuration. **h**, Heatmap showing the mean wave-origin probability as a function of oscillator position in the Grid configuration. **i**, Quantification of wave-origin probability in Grid and Loop simulations, revealing the same position-dependent organization observed in the organoid networks (**p = 9.5606e-10, n = 100 simulation each). Data represent mean ± SD (n = 8 networks for grid and n = 10 networks for loop networks generated in the same batches for 3 hiPS cell lines), Kruskal–Wallis test followed by Dunn’s multiple comparisons test with Holm correction or unpaired two-tailed t-test.

Correlation analysis revealed a dependence of network synchronization on connectivity architecture. In grid networks, centrally located nodes exhibited stronger synchronization with global network activity than peripheral organoids, consistent with their higher degree of connectivity (Figure 5b). In contrast, synchronization showed no comparable spatial dependence in loop networks. In both architectures, activity correlations decreased with increasing shortest-path distance between nodes, with a steeper decline in loop networks, indicating strong functional coupling between nearby nodes that progressively weakened with increasing network separation (Figure 5c).

Network-wide bursts propagated sequentially between organoids with measurable inter-organoid delays in both architectures (Figure 5d). In grid networks, propagation delays remained relatively consistent, whereas in loop networks, delays lengthened progressively as activity propagated across successive organoids over the course of a network event. We next examined whether connectivity architecture influenced where bursts originated. In grid networks, burst initiation was strongly biased toward nodes in the corner and occurred only rarely in centrally located nodes, whereas no positional bias was observed in loop networks (Figure 5e). Consistent with this organization, burst initiation entropy was lower in grid networks, indicating a more structured pattern of burst initiation, whereas loop networks displayed more randomly distributed initiation locations (Figure 5f). Thus, connectivity architecture determines not only the propagation dynamics of network-wide activity but also the spatial organization of burst initiation, assigning distinct functional roles to individual organoids within the network.

To determine whether these observations could be explained by network topology alone, we simulated the same network configurations using 18 coupled Kuramoto oscillators with identical intrinsic frequencies. The simulations recapitulated the experimentally observed position-dependent patterns of burst initiation, with wave origins preferentially localized to peripheral oscillators in grid networks but not in loop networks (Figure 5g–i). Thus, heterogeneous node connectivity is sufficient to generate spatially organized network activity, indicating that topology can shape the functional roles of individual nodes within a network.

### 2.7 Evoked Network Responses Encode Stimulation Location

To examine how the site of activity initiation shapes network responses, we electrically stimulated defined locations in fused and networked organoids and recorded evoked activity across the HD-MEA. Both configurations generated reliable, evoked responses across multiple stimulation sites (Figure 6a). Compared with fused organoids, networked organoids exhibited higher evoked firing rates, broader onset-latency ranges and greater sequence reliability (Figure 6b). While each stimulation site could reproducibly evoke defined firing sequences (Figure S4a), the order of activation differed between stimulation sites (Figure S4b). Stimulation location further shaped network synchrony and propagation. Stimulation of central organoids produced higher network-wide synchrony, whereas corner stimulation resulted in longer onset latencies (Figure 6c) while activation-order maps revealed distinct spatiotemporal propagation patterns across stimulation sites (Figure 6d).

**Figure 6.**
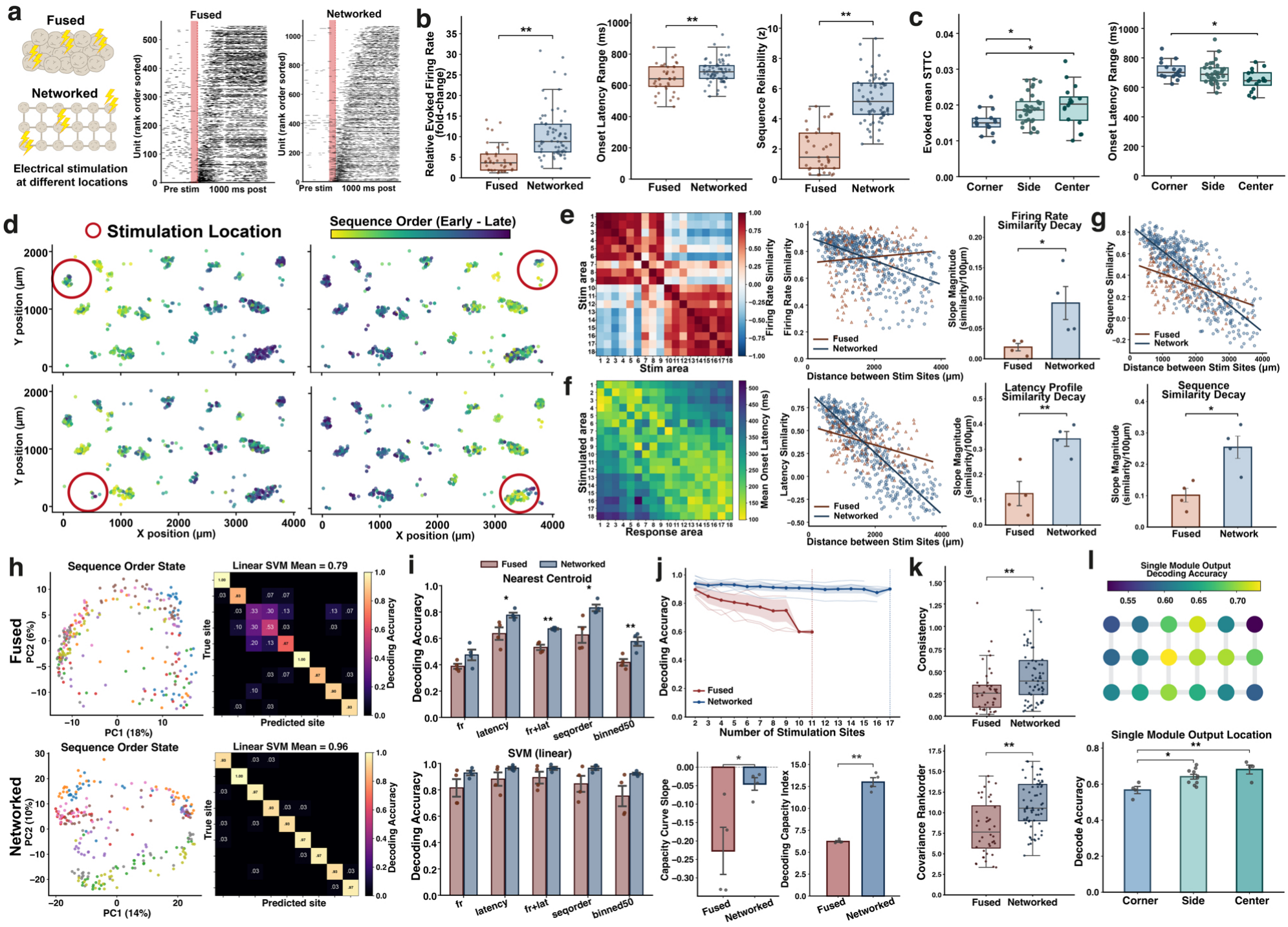
Structured organoid networks enable multi-input discrimination. **a**, Representative raster plot of responses following electrical stimulation at different sites in fused and networked organoids. **b**, Quantification of evoked responses in fused and networked organoids showed higher relative firing rate (**p = 9.05e-8), broader onset latency ranges (**p = 0.00738) and greater sequence reliability (**p = 9.69e-20) in networked organoids **c**, Position-dependent evoked responses, revealed that central organoids produced greater network synchrony (*p = 0.0221, 0.0168), whereas stimulation of corner organoids resulted in later mean onset latencies (*p = 0.0211). **d**, Representative maps of unit activation order following stimulation of four corner organoids. **e**, Correlation matrix of evoked firing rate responses in each organoid area across stimulation sites in networked organoids. Unit based firing rate response showed a stronger distance-dependent decrease in similarity in networked compared with fused organoids (*p = 0.04). **f**, Stimulation-site-dependent onset-latency matrix of organoid areas in networked organoids. Unit-based similarity profiles showed a stronger distance-dependent decrease in similarity in networked organoids (**p = 0.0085). **g**, Sequence similarity decreased with increasing distance between stimulation sites, with a stronger distance-relationship in networked organoids (*p = 0.011). **h**, Representative sequence order state of different stimulation sites (colored) in fused and networked organoids projected into PCA space, with corresponding confusion matrices for stimulation-site classification using a linear support vector machine. **i**, Stimulation-site classification accuracy using nearest-centroid (*p = 0.0341, 0.0197, **p = 5.6e-4, 0.00864) and linear support vector machine classifiers, showed higher decoding accuracy in networked organoids, with performance approaching 100%. Mean firing rate (fr), latency (lat), fr and lat, sequence order (seqorder) and firing rate binned in 50 ms bins (binned50) were used as features. **j**, Fused organoids had a steeper decline in decodability with increasing numbers of stimulation sites (*p = 0.034) and less stimulation sites, resulting in a lower decode-capacity index (**p = 0.001) compared to networked organoids (binned50, linear SVM). **k**, Echo-state property quantified by consistency (**p = 0.00529) and state space richness quantified by covariance rank (**p = 1.25e-5), were higher in networked compared with fused organoids. **l**, Stimulation-site decoding accuracy using onset latency features from individual modules for nine randomly selected stimulation sites using random forest classifier, showed higher decoding accuracy for central modules (*p = 0.0269, **p = 0.0057). Box plots show interquartile range with bars demonstrating 1.5x interquartile range, and the line marks the median. Bar plots represent mean ± SEM (n = 4 tissues per condition; fused: n = 40 stim sites; networked: n = 65 stim sites), one-way ANOVA with Tukey’s multiple-comparison test, unpaired or paired two-tailed t-test.

Although sequential propagation was also observed in fused organoids (Figure S4c), networked organoids exhibited slower propagation, longer sequence durations, a larger spatial extent of recruited units and greater net centroid displacement (Figure S4d, e).

The evoked responses also reflected the spatial separation between stimulation sites. Firing-rate responses and onset-latency profiles became less similar as the distance between stimulation sites increased, with stronger distance dependence in networked than in fused organoids (Figure 6e, f, S4f). Sequence similarity showed a similar distance-dependent relationship, which was more pronounced in networked organoids (Figure 6g). These findings indicate that modular connectivity shapes the propagation of evoked activity while preserving distinctions between spatially separated inputs.

We next assessed whether these response patterns supported stimulation-site decoding, a property relevant to reservoir computing. Evoked responses occupied distinct regions of state space, enabling stimulation-site classification using nearest-centroid, linear support vector machine (SVM), logistic regression and random forest classifiers (Figure 6h, i, S5). Networked organoids generally exhibited higher decoding accuracy and maintained near-ceiling performance across an expanded set of stimulation locations, up to 17 sites, whereas fused organoids could be reliably evaluated with up to 11 sites (Figure 6i, j). Consistently, decoding accuracy declined more steeply with increasing numbers of stimulation sites in fused organoids, resulting in a lower decode-capacity index (Figure 6j). Networked organoids also exhibited higher echo-state consistency and covariance rank, indicating more reproducible responses and higher-dimensional activity representations (Figure 6k).

Finally, we examined whether stimulation-site information could be decoded from individual modules and how readout location influenced performance. Classification remained possible using features recorded from a single output module, with the highest accuracy obtained using onset latency features and a random forest classifier (Figure S6a). Decoding accuracy from single output module decreased with increasing distance from the chip center and with increasing distance between the output module and stimulation sites, whereas modules containing more neuronal units supported higher accuracy (Figure S6b–d). Using output features from central modules individually provided higher decoding accuracy than peripheral modules (Figure 6l) and combining multiple central modules progressively improved performance (Figure S6e). Thus, stimulation-site information was decodable from individual modules to a degree that depended on their position. Notably, centrally located modules provided more informative readouts than peripherally located ones.

### 2.8 Nonlinear Integration of Convergent Inputs

Having established that stimulation location could be decoded from networked organoids, we next investigated whether simultaneous stimulation at two sites generated distinct population responses that could be decoded beyond the linear superposition of the corresponding single-site responses. We stimulated the four corner organoids either individually or simultaneously in pairs, while recording responses from the four central organoids (Figure 7a). Paired stimulation evoked higher population firing rates (Figure 7b, c) and shorter response latencies (Figure 7d) than individual stimulation, indicating that convergent inputs elicited distinct population responses. We next tested whether these responses could distinguish among the 10 possible stimulation combinations (four single-site stimulations and six paired stimulations). Notably, the SVM classification successfully discriminated between the stimulations. The accuracy significantly reduced following AP5 and CNQX treatment, implicating glutamatergic synaptic transmission in the discrimination of combined inputs (Figure 7e, f).

**Figure 7.**
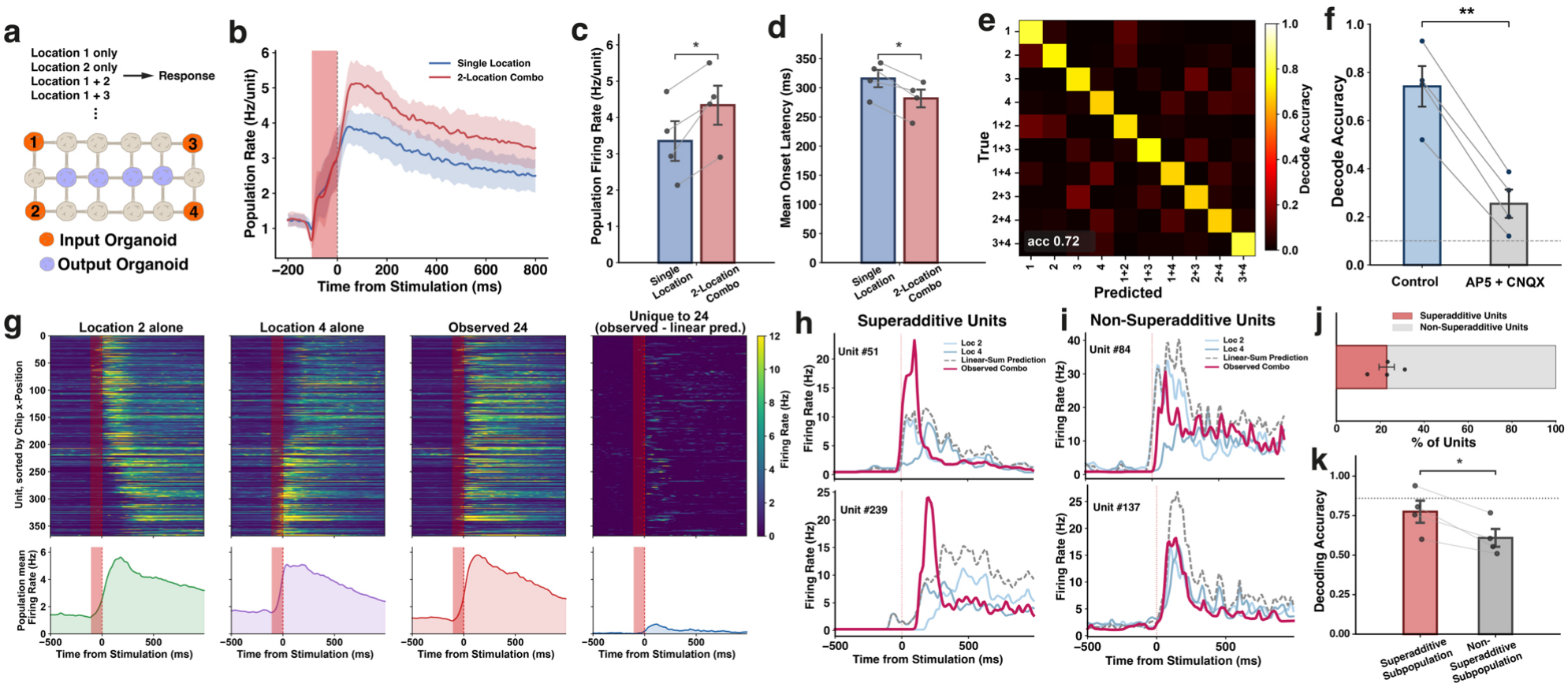
Nonlinear integration of converging inputs through superadditive neural responses. **a**, Schematic illustration of the paired simultaneous stimulation decoding task. **b**, Mean evoked population rate of single location stimulation and paired location stimulation (2-Location Combo). **c, d,** Paired location stimulations evoked higher firing rates (**c,** *p = 0.0201) with lower onset times (**d**, **p = 0.0152) compared to single location stimulations. **e,** Confusion matrices for classifying the 10 stimulation combinations. **f.** AP5 and CNQX treatment reduced the decoding accuracy (**p = 0.0009). **g**, Representative firing-rate heatmaps showing responses to individual stimulation locations and paired-location stimulation, alongside residual activity after subtracting the two individual stimulation responses from the observed paired-stimulation response. **h**, Representative units exhibiting superadditive responses to paired stimulation, and **i**, units exhibiting subadditive or additive responses. **j**, Quantification of superadditive unit population. **k**, Decoding accuracy for classifying paired-location stimulation using the same number of down-sampled units (10% of the output units) show statistically higher accuracies (*p = 0.0155) when superadditive units where used. Dashed line indicates the decoding accuracy level when all output units were used. Bar plots represent mean ± SEM (n = 4 networked organoids), paired two-tailed t-test.

To further characterize the integration of simultaneous inputs, we compared observed paired-stimulation responses with predictions from linear summation and nonlinear integration models, including max rule and divisive normalization (Figure S7). Nonlinear models provided a better fit to the observed responses than linear summation of the two single-site stimulations, although some activity remained unexplained. We therefore calculated the residual activity by subtracting the two single-site stimulation responses from the observed paired-stimulation responses, isolating activity beyond linear summation (Figure 7g). At the single-unit level, this analysis identified units exhibiting superadditive responses^[41]^, characterized by excess activity during paired stimulation relative to the sum of their individual responses (Figure 7g, h). Although most units exhibited additive or sub-additive responses, superadditive units accounted for approximately 20% of the responding population (Figure 7h–j). To assess their contribution to information encoding, we compared decoding performance between down-sampled subpopulations of either superadditive or non-superadditive units. Decoding accuracy was substantially higher for the superadditive subpopulation and approached the accuracy achieved using the entire output population. Thus, a relatively small subset of superadditive units carried a disproportionately large amount of information distinguishing paired-stimulation combinations (Figure 7k). Together, these findings show that networked organoids integrate convergent inputs nonlinearly, and that a small subpopulation of superadditive units contributes largely to representing simultaneous inputs.

## 3 Discussion

A central challenge in organoid research is to reproduce not only local circuit complexity but also the distributed organization of neural circuits across scales. Here, we developed a microfluidic HD-MEA platform to construct brain organoid networks with defined connectivity and programmable topology. Using networks of up to 18 organoids, we show that network scale and architecture shape neural activity, propagation, and the representation of external inputs.

Our approach combines small, developmentally organized cortical organoids with engineered long-range axonal connections while preserving the spatial separation and identity of individual modules. This design captures an important feature of the brain, in which anatomically distinct regions communicate through long-range connections.

Comparison of single, fused, and networked organoids showed that controlled inter-organoid connectivity produced functional organization that could not be explained simply by increased cell number. Although fused and networked tissues were generated from the same number of organoids, only networked organoids exhibited significant network-level increases in modularity, small-worldness, and highly connected hub neurons. These features reflect organizational principles of biological neural networks, in which distributed function is supported by structured rather than homogeneous connectivity^[10,11]^.

Network structure also shaped population dynamics. Networked organoids exhibited more frequent, temporally variable, and diverse burst patterns while retaining reproducible local and network-wide activity motifs. These reproducible spatiotemporal motifs may represent functional “packets” that are combined through network connectivity to generate a broader repertoire of distributed activity patterns, consistent with the packet framework proposed for cortical population activity^[21,42,43]^.

Furthermore, increasing the number of connected organoids produced systematic scaling relationships in network structure and population dynamics. Interestingly, the number of observed co-activation states increased approximately exponentially with network size, suggesting that adding modules can disproportionately expand the accessible space of coordinated activity. This provides a tractable system for investigating how the interconnection of neural modules shapes activity as networks increase in scale.

Grid and loop architectures exhibited distance-dependent functional coupling, with the steeper decline in loop networks suggesting that redundant paths can preserve interactions across longer distances. Topology also shaped the functional roles of individual nodes. Highly connected central organoids showed stronger synchronization with global activity, whereas sparsely connected corner organoids preferentially initiated network-wide bursts. This source–receiver asymmetry is consistent with network control theory^[44]^ and with the source–sink organization of cortical networks, in which highly connected regions tend to integrate propagating activity whereas weakly connected regions preferentially act as sources of traveling waves^[45–47]^. Kuramoto simulations based solely on network topology reproduced the spatial bias of burst initiation, supporting a role for connectivity architecture in generating functional specialization. Together, these findings demonstrate how programmable topology can be used to investigate structure–function relationships in human neural circuits.

Network architecture also shaped the representation of external inputs. Stimulation at different locations produced distinct firing-rate and activation-order patterns in networked organoids, with response similarity decreasing with stimulation-site distance, whereas this spatial dependence was weaker in fused organoids. Consistent with this, stimulation-site decoding accuracy was higher in networked than fused organoids. Stimulation location could also be decoded from individual output organoids, with centrally located organoids providing the most informative readouts.

Beyond encoding individual inputs, networked organoids also integrated convergent inputs nonlinearly. Most notably, a relatively small subpopulation of superadditive units, whose responses to simultaneous stimulation exceeded the sum of their responses to each input alone, carried a disproportionately large amount of the information distinguishing combinations of simultaneous inputs. This mechanistically exhibits similarity to the neuronal mixed selectivity, in which nonlinear responses to combinations of inputs are thought to generate rich population representations that facilitate stimulus discrimination ^[41,48]^. It is also consistent with previous findings that small, selectively identified neuronal populations can carry a substantial fraction of the information available in larger neural ensembles ^[49]^.

Together, these findings provide a controllable framework for studying how large-scale connectivity shapes human neural function and for tuning neural information processing. It extends previous reservoir-computing approaches in patterned neuronal cultures^[50,51]^ to three-dimensional human neural tissues, where network architecture becomes a design variable for shaping neural computation. Network size expands the repertoire of coordinated activity states, topology shapes functional specialization and activity propagation, and modular connectivity improves the separability and consistency of input representations. Although the present study does not establish optimized computational performance, it demonstrates that these architectural parameters can be systematically manipulated to shape neural representations.

In summary, these findings establish designable organoid networks as a controllable framework for investigating how the organization and interconnection of repeated neural circuit elements can give rise to increasingly complex patterns of neural activity and information processing, including the nonlinear integration of convergent inputs.

## 4 Methods

### 4.1 Cell Culture

#### 4.1.1 Human iPS cell culture

The use of human iPS cells was approved by the Institute of Industrial Science, The University of Tokyo and were handled in accordance with approved protocols. 3 human iPS cell lines were used in this study, which were obtained from Kyoto University through RIKEN Bioresource center cell bank (409B2, HPS0076) or purchased (30HU-002, iXCells and SCTi004-A, STEMCELL Technologies). HiPS cells were cultured in mTeSR plus medium on Matrigel coated tissue-cultured 12-well plates. Culture media was changed every other day and passaged at 80% confluency. Here, hiPSCs were washed with phosphate buffered saline (PBS) without calcium and magnesium, lifted off the plate with ReLeSR reagent (Stemcell Technologies) and seeded into new Matrigel coated wells at 1:15 ratio.

#### 4.1.2 Brain organoid formation and plating

Brain organoid culture was adapted from previously reported protocols^[25,28]^. HiPS cells were dissociated at 80% confluency through 3 min incubation in TrypLE Express. Cells were resuspended in DMEM/F12 with HEPES and centrifuged at 250 g for 5 min. 500 cells per microwell (9 million cells in total) were seeded into WELLBAG S-500 (Toyo Seikan Group Holdings Ltd, 11000-05) in mTeSR plus supplemented with 10 µM of Y-27632. 24 h later, formed spheroids were transferred into T25 cell culture flask and cultured in neural induction media (NIM), consisting of DMEM-F12 with HEPES, 15% (v/v) knockout serum replacement, 1% (v/v) minimal essential media non-essential amino acids (MEM-NEAA), and 1% (v/v) Glutamax, supplemented with 100 nM LDN-193189, 10 µM SB431542, and 5% (v/v) heat-inactivated FBS on an orbital shaker at 60 rpm. On day 2, NIM was replaced without the supplement of FBS and then changed every other day until day 10. From day 10 to 18, culture medium was replaced to neural differentiation media 1 (NDM1), consisting of 1:1 mixture of DMEM/F12 with HEPES and Neurobasal medium, 0.5% (v/v) N2 supplement, 1% (v/v) B27 supplement without vitamin A, 1% (v/v) Glutamax, 0.5% (v/v) MEM-NEAA, 2.5 µg/ml human insulin solution, and 1% (v/v) Penicillin/Streptomycin/Amphotericin (PSA) (Sigma, A5955). On day 18, culture medium was replaced with neural differentiation media 2 (NDM2), consisting of Neurobasal medium, 0.5% (v/v) N2 supplement, 1% (v/v) B27 supplement with vitamin A, 1% (v/v) Glutamax, 0.5% (v/v) MEM-NEAA, 2.5 µg/ml human insulin solution, 200 µM ascorbic acid, and 1% (v/v) PSA, supplemented with 20 ng/ml brain derived neurotrophic factor (BDNF). Differentiated organoids were plated after 28 days to generate single fused or networked organoids directly on the HD-MEA. After plating, with each media change, culture media was stepwise switched (25% steps) to Recording Media (RM) consisting of BrainPhys media, supplemented with 2% (v/v) B27 supplement with vitamin A, 0.5% (v/v) N2 supplement, 1% (v/v) Glutamax, 1% (v/v) PSA and 20 ng/ml BDNF. Cells were kept at 37 °C and 5% CO2 and half media change was performed every 3-4 days after day 28.

#### 4.1.3 PDMS microfluidic device fabrication

A master mold was fabricated, and polydimethylsiloxane (PDMS) device was molded from the master mold. The master mold was generated through 3D printing. The model was designed using Fusion360 (Autodesk) and exported as a stereolithography (.stl) file. The slicing software (Chitubox v1.8.1) was used to add a support structure and to prepare the Chitubox file (.ctb) to print with a layer height of 0.05 mm, exposure time of 1.8 s and a lift speed of 60 mm/min. The file was loaded in the 3D printer (Phrozen Sonic Mini 8K) and printed using Phrozen Aqua Gray 8k resin. 3D printed structures were washed in 70% ethanol 3 times and sonicated for 5 min to clean any uncured residual resin. Following, they were dried under a stream of air and further cured under ultraviolet (UV) illumination (Taitec, Crosslinker XL-200). To facilitate silicone transfer molding, the printed master mold was surface treated with fluorosilane in a vacuum chamber for 1 h. Microfluidic device was made with a PDMS silicone elastomer kit Sylgard184 (Dow Corning). Silicone elastomer and a curing agent were mixed at a weight ratio of 10:1, degassed, poured onto the 3D printed master mold until the height of the pillars, and cured in the oven at 80 °C for at least 2 h.

#### 4.1.4 Networked organoid generation

A culture treated 12 well plate or sterilized HD-MEA were coated 0.01% poly-L-lysine overnight at 37 °C. After three washes with dH2O the surface was dried. Microfluidic devices were prepared by soaking the device in 70% ethanol to disinfect and then were attached onto a surface of a well plate after drying. After attachment, internal channels and chamber of PDMS chip were rinsed with anti-adherence rinsing solution and subsequently washed with dH2O. The PDMS device was again dried and then attached to a well in a culture treated 12 well plate or onto the sensing area of the HD-MEA. Next, brain organoid at day 28 were placed into each of the holes of the culture device using wide-bore pipette tip. Axons from the organoid start extending on the surface. Given the physical restrictions of the PDMS culture chip, axons can only elongate along the channel and spontaneously assemble into a bundle after 2 weeks in culture.

### 4.2 Experimental set up

#### 4.2.1 Electrophysiology recordings

A CMOS-based HD-MEA (MaxOne, MaxWell Biosystems, Zurich, Switzerland) was used for the experiment. The system features 1024 configurable readout channels and records with a sampling rate of 20 kHz. All recordings were conducted inside a cell culture incubator at 37 °C and 5% CO2 24 h after media change using the MaxLab Live Software (v.25.1.8.2 MaxWell Biosystems AG, Switzerland). First, an activity scan assay was performed by recording multiple defined areas of the MEA. Scanning result were used to identify active electrodes based on firing frequency and spike amplitude and readout channels were routed to the 1024 most active electrodes.

#### 4.2.2 Electrical stimulation

Extracellular electrical stimulation was performed using the MaxOne HD-MEA platform controlled through the ‘maxlab’ Python API. At each stimulation site, three electrodes were connected to stimulation units and stimulated simultaneously using identical stimulation parameters. Symmetric biphasic voltage pulses (600 mV, 200 µs per phase) were delivered with equal positive and negative phases. At each stimulation site, trains consisting of ten biphasic pulses were delivered at 100 Hz. Each stimulation was repeated 30 times with an interval of 10 s and stimulation timestamps and pulse parameters were logged for each recording. The same stimulation protocol was applied to networked and fused organoids. Depending on recordability of the tissue, between 15 and 17 stimulation sites/organoids were tested in networked organoids, resulting in a total of 65 stimulation-site recordings across four tissues. Stimulation sites in fused organoids were selected to match the spatial distribution and inter-site spacing of stimulation sites in networked organoids. This resulted in fewer available stimulation sites, with 9–11 spatially distributed sites tested per fused tissue, yielding a total of 40 stimulation-site recordings across four fused tissues. All recordings were performed using identical stimulation parameters. For stimulations with drugs, AP5 and CNQX was added to reach a concentration of 30 µM and 20 µM in the culture media respectively. Cells were incubated for 10 minutes before starting the experiment containing the drugs.

### 4.3 Data Processing

#### 4.3.1 Spike sorting

Spike sorting was performed using a custom Python pipeline based on SpikeInterface^[52]^ and Kilosort2^[53]^. Raw extracellular recordings were band-pass filtered between 300–6000 Hz. The filtered traces were then spike sorted using the Kilosort2 algorithm using default parameters. Next, spike sorted units were automatically curated by excluding units with more than 2% of interspike intervals smaller than 1.5 ms and firing rates <0.05 Hz.

#### 4.3.2 Activity correlation analysis

Spike sorted units were assigned to each of the 18 organoids. Spike times per organoid were pooled and binned into 100-ms bins across the full recording duration and smoothed with a moving-average filter. Pearson correlation coefficients were computed pairwise between the smoothed traces of all 18 organoids, producing an 18 × 18 correlation matrix. Mean correlation coefficients was calculated as a single summary index of overall synchrony across organoids in the recording. The spatial distance (number of channels) between each pair of organoids was defined in the network. Pairwise correlation coefficients were grouped according to their corresponding distance (1 to 7 channels in grid or 1 to 9 in loop) and averaged within each distance bin, yielding a correlation-distance profile that characterized the spatial decay of synchrony across the network. For each organoid correlation coefficient with the other organoids activity was calculated and normalized as a ratio to the mean of all 18 correlations per recording. These per-organoid values were visualized spatially by plotting them at each organoids known position and color-coding by correlation strength.

#### 4.3.3 Functional connectivity analysis

Spike-sorted unit data were imported to SpikeLab^[54]^. Pairwise functional connectivity between all recorded units was quantified using the Spike Time Tiling Coefficient (STTC) with a coincidence window of 20 ms. To evaluate statistical significance, we generated 10 surrogates per recording by randomly swapping spikes between units and time bins while keeping each unit’s firing rate and time bin’s population rate fixed based on shuffling procedure reported by Okun^[55]^. STTC was recomputed for each surrogate and observed pairwise STTC values were z-scored against this null distribution. Binary undirected graphs were constructed by applying a threshold that combined absolute STTC value higher than 0.35 with z-score significance of at least 2.5. An edge was drawn between two units only when the threshold criterion was met. Edge weights were set to the absolute STTC value. All graph objects were constructed and analysed using the NetworkX library^[56]^. For each graph, the following network metrics were computed: number of nodes, number of edges, connection density, mean degree, standard deviation of degree, maximum degree, and small worldness. Network diameter was computed with the largest connected component. Functional communities were identified using the greedy modularity optimisation algorithm as implemented in NetworkX. Modularity Q and the number of detected communities were calculated for each graph. Hub nodes were defined as units whose degree exceeded the mean degree by more than two standard deviations.

#### 4.3.4 Burst analysis

Spike times of spike sorted units were pooled to construct a population raster. Population spike counts were binned at 50-ms resolution and smoothed with a Gaussian filter (`σ` = 10 bins) to obtain the population firing-rate signal. Bursts were identified as local maxima of the population firing rate that exceeded a detection threshold of 0.6 × the root-mean-square (RMS) of the firing rate and were separated from the preceding peak by at least 1000 ms. Peaks closer together than this minimum separation were merged into a single burst. For each detected burst, a peri-burst segment of the population rate was extracted, spanning from 1.5 x burst width before the peak to 2.5 x burst width after the peak. Burst onset and offset were defined as the nearest time points before and after the peak at which the population rate fell below the overall mean firing rate, and burst duration was calculated as the interval between these crossings. Pairwise Pearson correlation coefficients were computed across all extracted burst waveforms to quantify the similarity of bursts within a recording. Burst frequency was calculated as the total number of detected bursts divided by the recording duration. Inter-burst interval was calculated as the mean of the time differences between consecutive burst peaks and its coefficient of variation was calculated as the standard deviation of these inter-peak intervals divided by their mean. Mean burst-peak amplitude was calculated as the mean of the population rate values at all detected burst peaks and its coefficient of variation was calculated as the standard deviation of burst-peak amplitudes divided by their mean.

#### 4.3.5 Burst sequence analysis

Burst sequence analysis^[6]^ was performed using the SpikeLab^[54]^ framework. To characterise the temporal sequence of neural activation within bursts, unit firing rates were extracted around each burst peak in a ±10 s window (10 ms bins, 100 ms Gaussian smoothing). The analysis window for rank-order computation was restricted to ±1.5× the mean burst width around each burst peak. Units that fired at least two action potentials in at least 80% of the bursts were defined as active backbone units. For each burst, active units were ranked by the time of their peak firing rate within this window, yielding a rank vector. The rank-order correlation between all pairs of bursts was computed as the Spearman correlation of their respective rank vectors (minimum 3 co-active units per pair). To obtain a z-score, the mean pairwise Spearman correlation was compared to a null distribution generated by 100 random permutations of the unit–burst assignment, with the z-score defined as the observed mean minus the shuffle mean divided by the shuffle standard deviation. Organoids with less than 10 units or no clear bursts were excluded from the analysis.

For burst classification, each detected burst was represented by a vector describing its spatiotemporal firing pattern. Each burst window was divided into 10 equal-width time bins, and the number of spikes from each unit was counted in each bin. The resulting matrix was flattened to generate a feature vector for each burst. Feature vectors were projected using principal component analysis (PCA), and k-means clustering was performed on the resulting PC scores with the number of clusters (k) varied from 2 to 4. Candidate solutions were retained only when each cluster contained at least four bursts, and the optimal number of clusters was selected based on the highest silhouette coefficient among the retained solutions. Sequence reliability was then evaluated within the resulting burst-type clusters. Sequence reliability was calculated across all bursts without distinguishing burst types (“before split”). Following clustering, sequence reliability was calculated separately within each burst-type cluster. The mean sequence-reliability z-score across clusters was reported as “after split, mean”, and the highest cluster-specific z-score was reported as “after split, max”.

#### 4.3.6 Network scaling analysis

For each functional metric, four two-parameter models were fitted to the recording-level values y as a function of scale x by ordinary least squares. Linear (y = a + bx), logarithmic (y = a + b ln(x)), power law (y =*e^a^ x^b^*, fitted as ln(y) on ln(x)) and exponential (*y=e^a+bx^*, fitted as ln(y) on x). Goodness of fit was always computed as R² = 1 − SS_res_/SS_tot_ on back-transformed predictions. For each metric, the model with the highest R² was selected and drawn in its figure.

For the analysis of coactivation states, spike activity were binned at 50 ms. Units were assigned to the individual organoid’s spatial area on the array. Each area’s summed spike count per bin was thresholded at its own 60th percentile, and an organoid/area was defined as active in a bin if its count exceeded that threshold. The resulting k binary activity values in each bin were combined into a co-activation state. The number of distinct states was the count of unique state labels observed in the recording. Across recordings (matched in the number of 50-ms bins across network sizes), the distinct-state count was regressed on N by least squares after log₂ transformation, so exponential growth corresponds to a constant multiplicative increase in distinct states per added organoid.

#### 4.3.7 Burst propagation analysis

Spike sorted units were again assigned to each of the 18 organoids and areas containing at least 10 units were included in the analysis. Population firing-rate and bursts were calculated separately for each organoid from the spike trains of units assigned to that organoid. Spike activity was binned at 1 ms and smoothed with a 20-ms boxcar filter followed by a Gaussian kernel. For each detected burst, the onset of activity was determined separately for each organoid. An organoid was considered to participate in a burst when its population firing rate exceeded 50% of its peak response above baseline. For participating organoids, onset was defined as the first time point at which the population rate exceeded 20% of its peak response above baseline. Propagation sequences were defined by ordering participating areas according to their onset times. For visualization, propagation-path maps were generated by plotting each area according to its fixed position within an 18-area grid and coloring areas according to their delay relative to the earliest activated area. The spatial distribution of burst initiation was further quantified using normalized initiator entropy.

#### 4.3.8 Evoked response analysis

All analyses were performed using curated spike sorted data from concatenated recordings of each stimulation experiment, with shared unit identities maintained across all recordings per tissue. Stimulation artifacts were removed from raw traces before spike sorting using a template-subtraction approach. For each channel, an empirical artifact template was generated by averaging the raw voltage trace within a window extending from 2 ms before to 7.5 ms after the corrected stimulation-pulse time across repeated presentations of the pulse. The resulting template was subtracted from each corresponding stimulation event to obtain artifact-corrected recordings. Recordings from each chip were then spike-sorted using Kilosort2. Following spike sorting and post-curation, units with a pulse-lock fraction ≥0.5 (spikes within ±1.5 ms of stimulation pulses) were further excluded.

Evoked responses were analyzed in a 1 sec time window 2 ms after the last stimulation pulse. Population firing rate was calculated as spikes per second per unit, and mean STTC as the average pairwise STTC across units. Sequence reliability quantified the reproducibility of trial-by-trial unit activation order across repeated stimulation using rank-order correlations relative to a shuffled null distribution. Onset latency was calculated as the time of first spike after last pulse of stimulation for each responsive unit. Response propagation was characterized by the spatial distribution and temporal ordering of responsive units, with activation sequences ranked according to their peak firing rate.

To quantify the spatial organization of evoked responses, stimulation-site pairs were compared using their physical distance on the MEA. Response and latency similarity was calculated as the Pearson correlation between stimulation-site-specific profiles of evoked firing rates and mean onset latency profiles respectively. Sequence similarity was calculated using Spearman rank correlation. Similarity and onset matrix of networked organoids were displayed on organoid based analysis. For comparisons between fused and networked tissue similarities were calculated using unit-based correlation. Distance-dependent changes in response, latency, sequence, and temporal-profile similarity were quantified by fitting ordinary least-squares regression models to each tissue and metric.

#### 4.3.9 Stimulation-site classification and echo-state property analysis

Evoked responses were represented using four feature sets: mean firing rate across units, mean onset latency across unit, the combination of firing rate and latency, and temporally resolved firing rate features obtained by binning spike counts into 50-ms bins. Feature vectors were standardized before classification. Stimulation site was decoded using linear support vector machines, nearest-centroid classification, logistic regression, and random forest models, with stratified cross-validation. To quantify how decoding accuracy changed with the number of stimulation sites (N), an ordinary least-squares linear regression was fitted to decoding accuracy as a function of N across the full observed range of N. The slope of the fitted line was used for the quantification. The decoding capacity index was calculated as the area under the decoding capacity curve across the full available range of N, using the trapezoidal rule.

Echo-state reservoir properties were quantified for each stimulation-site recording from the trial-wise, evoked population state, defined as the response vector in the 0-1 s window following each stimulus train, using per-unit onset latency for consistency or per-unit firing rate for covariance rank. Two metrics were adapted from a previous report by Ebato^[57]^. Consistency used the trials of a recording in place of that study’s replica reservoirs driven by a shared input. The first trial served as the reference, and each of up to 10 subsequent trials, indexed by i, served as a replica. Consistency was then defined as Θ = Σᵢ Cᵢ, where C`ᵢ` is the squared Pearson correlation between the i-th replica and reference response vectors. Covariance rank was computed from the state-collection matrix `Ω`, whose rows concatenate each trial’s state vector, its element-wise square, and a bias term. Because the integer rank of `ΩᵀΩ` saturated at its ceiling in nearly every recording, we instead report a continuous effective rank, the participation ratio of `Ω`’s singular values, as a graded measure of the effective dimensionality of the response space.

#### 4.3.10 Combined input integration analysis

Trial-averaged firing rates were calculated for each unit and stimulation condition using 10-ms bins and Gaussian smoothing, aligned to the end of the stimulus train. Visualization was restricted to units in the four central modules that were ordered by their physical x-position across the array. Model-predicted responses were generated using the fitted parameters for each unit. Residuals were calculated for each unit and time bin as the difference between the observed and predicted responses. For the identification of superadditive units, averaged firing-rate traces were obtained for paired and corresponding single-location stimulation conditions. The expected response under linear summation was calculated by adding the responses to the two individual stimulation locations. The superadditive response was defined as the maximum positive difference between the observed paired-stimulation response, and the predicted response. To exclude low-amplitude peaks, units were classified as superadditive for the respective stimulation pair when their peak superadditive response exceeded 10% of the maximum evoked firing rate across all units in the corresponding chip and stimulation combination.

For the prediction models, three candidate models were evaluated to describe how these individual responses combine to produce the observed response to simultaneous stimulation. The simplest model assumed linear summation of the individual inputs with no interaction between them, Ŷ = Σᵢ Xᵢ. The max rule model^[58]^ instead assumed that the combined response is dominated by whichever input drives the unit most strongly, Ŷ = max(w₁X₁, w₂X₂, …, wₖXₖ), with one non-negative weight parameter wᵢ per location. Next, we fit a divisive normalization model^[59,60]^, in which the weighted sum of inputs is divided by a term that scales with the total local drive, Ŷ = (Σᵢ wᵢXᵢ) / (σ + Σᵢ Xᵢ), with one weight parameter per location and a constant σ.

Goodness-of-fit was quantified using the coefficient of determination (R^2^). For each model and stimulus combination, observed and predicted responses were pooled across all units and time bins within the fitting window, and (R^2^) was calculated as R² = 1 − Σ(Y−Ŷ)²/Σ(Y−*Y̅*)², where *Y̅* represents the mean observed response across all units and time bins within the fitting window.

#### 4.3.11 Statistics and reproducibility

Statistical tests used, and the number of technical and biological replicates for all experiments are mentioned in figure legends. Statistical analyses were completed from a minimum of 3 replicates and significance was assigned for p-values < 0.05. All statistical tests and graphical representations were performed using MATLAB 2020a or Python.

### 4.4 Kuramoto network model

Neural population activity was modelled in MATLAB (MathWorks) as a network of N = 18 coupled phase oscillators arranged on a 6 × 3 lattice, representing a simplified organoid network, under the two condition configurations. In the grid configuration, nodes were connected to their nearest neighbors along the horizontal and vertical axes and in the loop configuration, the same lattice was instead connected such that every node was symmetrically connected to its neighbors. In both cases, connectivity was encoded as a binary, undirected, symmetric adjacency matrix. Network dynamics followed the classical Kuramoto model^[61]^ of coupled phase oscillators, in which each unit i evolves as dθᵢ/dt = ωᵢ + K Σⱼ Aᵢⱼ sin(θⱼ − θᵢ) + ηᵢ(t), where ωᵢ = 2πfᵢ is the natural angular frequency, K is a global coupling strength, and ηᵢ(t) is an independent noise term. The coupling strength was set to K = 0.9, a moderate value chosen to produce a partially synchronized regime and oscillators shared a fixed natural frequency fᵢ = 0.2 Hz, chosen to be of the same order of magnitude as the burst rate in organoids. Additive noise ηᵢ ∼ N(0, 0.2²) was included at each step to introduce physiological variability and prevent the network from settling into perfect, noise-free synchrony. Initial phases were drawn uniformly from [0, 2`π`) so that no synchrony was imposed at t = 0. Both systems were integrated with the explicit Euler method (dt = 0.01 s), and the full phase trajectory θᵢ(t) was stored for all oscillators and time steps. Network synchrony at each time step was measured by the Kuramoto order parameter R(t) = |(1/N) Σᵢ exp(i θᵢ(t))| ∈ [0,1]. Discrete wave events were identified as local maxima of R(t) exceeding a threshold of 0.7, with a minimum temporal separation of one oscillation period (1/f`ᵢ`) imposed between consecutive detections to prevent noise-driven fluctuations from being counted as separate events. At each wave event time, the phases of all oscillators, were wrapped to [0, 2π), and the oscillator with the minimum wrapped phase was assigned as the wave origin of that event. Wave origin assignments were accumulated across all detected wave events into a per-oscillator count, then normalized to an empirical origin probability.

### 4.5 Immunohistochemistry

Cells and tissues were fixed in 4% paraformaldehyde for 1 h and washed 3x with PBS. Organoids for tissue sectioning were incubated for at least 1 day at 4 °C in PBS containing 30% w/v sucrose. Next, organoids were transferred into Optimal Cutting Temperature compound (OCT) and snap frozen at −80 °C. Frozen tissues were sectioned into 20 µm thick sections and transferred onto a glass slide. For staining, whole organoids and sectioned tissues were permeabilized for 30 min in PBS containing 0.1% Triton-X100 and then washed 3 times with PBS. Next, cells were blocked for 1 h in PBS with 2% Goat Serum at room temperature. Following, cells were incubated overnight at 4 °C in primary antibodies in PBS containing 2% Goat Serum. Primary antibodies used were chicken anti-TUJ1 (Novus Biologicals, NB100-1612), mouse anti-MAP2 (Merck, MAB3418), rabbit anti-Nestin (Abcam, ab105389), mouse anti-Pax6 (Santa Cruz Biotechnology, sc-81649), rabbit anti-Synaptophysin (Abcam, ab16659) and rabbit anti-Nanog (Abcam, ab80892) at 1:500 dilution. After 3 rinses in PBS, cells were incubated for 2 h at room temperature in secondary antibodies (1:500) in PBS containing 2% Goat Serum. Cell nuclei were labelled by incubating cells in PBS with 1:1000 Hoechst solution for 10 min, followed by 3 rinses with PBS.

### 4.6 Bulk-RNA Sequencing Analysis

Organoids were transferred to 1.5-mL tubes, lysed in 200 µL TriPure reagent and vortexed until completely homogenized. 40 µL Chloroform was added and samples were vortexed, incubated for 15 min at room temperature, and centrifuged at 12,000 rpm for 15 min at 4 °C. The aqueous phase was transferred to a fresh RNase-free tube, and RNA was precipitated with an equal volume of isopropanol for 5–10 min at room temperature before centrifugation at 12,000 rpm for 10 min at 4 °C. The resulting RNA pellet was washed with 200 µL of 75% ethanol and centrifuged at 12,000 rpm for 5 min at 4 °C. After removal of residual ethanol, the pellet was air-dried for 2 min and resuspended in 20 µL water. RNA concentration and purity were assessed by NanoDrop spectrophotometry and were stored at −20 °C until subjected to RNA sequencing.

All analyses were performed in R (v4.4.3). Gene symbols were mapped from Ensembl identifiers using the GENCODE v45 primary assembly annotation. To characterize transcriptional maturation across developmental stages, expression was visualized. Raw counts were averaged across biological replicates (week 8: n = 3; week 12: n = 3) and log2(x + 1) transformed. Values were centered relative to the hiPSC baseline, such that each displayed value represents the log2 fold change relative to hiPSC. Heatmaps were generated using pheatmap with a symmetric per-dataset color scale. Raw gene-level read counts were imported from HTSeq-compatible count files. Genes with fewer than 10 counts were excluded prior to statistical testing.

## Author Contributions

T.D. and Y.I. designed the experiments and wrote the manuscript. Y.I. supervised the study. T.D performed the experiments and analyzed the data of organoids. A.A. performed and analyzed RNA sequencing experiments. T.S. and T.v.d.M. offered numerous suggestions and comments on data analysis of firing sequences. S.N. offered numerous suggestions and comments on data analysis of stimulation experiments.

## Acknowledgements

This work was supported in part by a Grant-in-Aid for Challenging Research (Pioneering) from the JSPS (20K20643); a Grant-in-Aid for Transformative Research Areas (20H05786, 24H02307, 25H02596); AMED-CREST (JP20gm1410001, 24wm0625318, 25wm0625323); JSPS Core-to-Core Program (JPJSCCA 20190006); HFSP (RGP012/2024) and the Institute for AI and Beyond. The study was also supported by JST SPRING (JPMJSP2108), the ANRI fellowship, a Grant-in-Aid for Research Activity Start-up from JSPS (25K23557), and by the special fund of Institute of Industrial Science, The University of Tokyo.

## Data Availability

All data that support the findings of this paper are presented within the paper and the Supplementary Information. Bulk RNA-seq data (GEO) used in this study will be deposited to NCBI. Any additional information about the data reported in this paper is available from the lead contact upon request.

