## supplementary information for "Nonlinear Scaling of Functional Properties in Designable Brain Organoid Networks"

*E-mail: yikeuchi@iis.u-tokyo.ac.jp

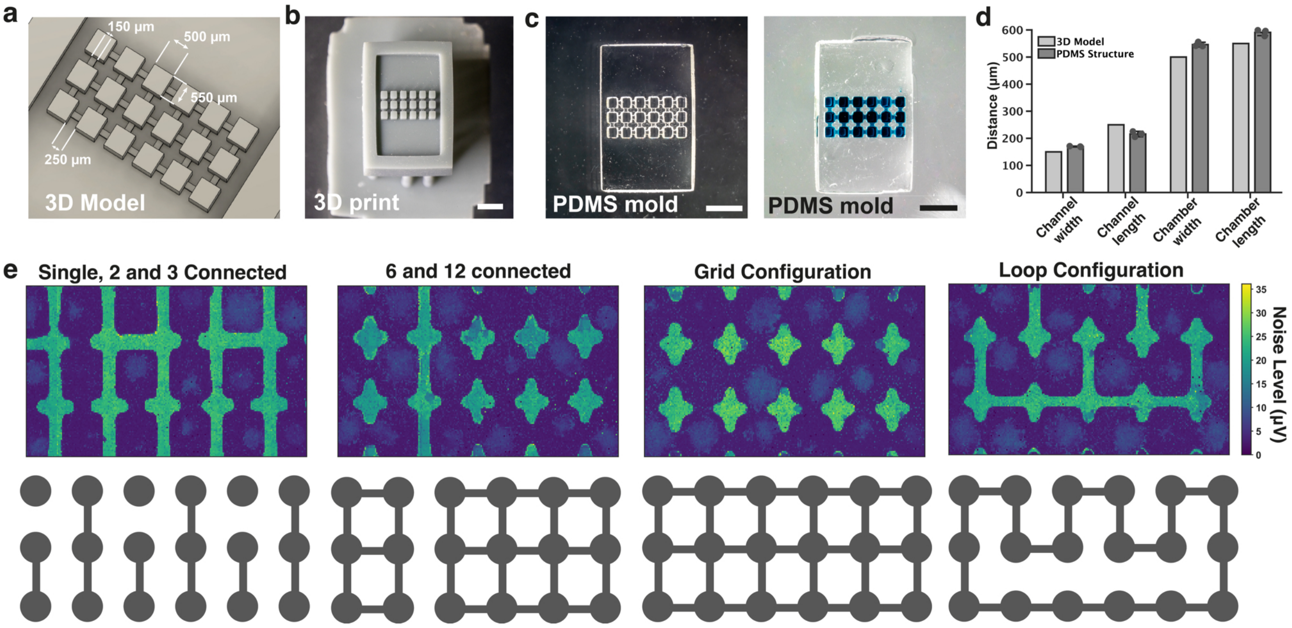


**Figure S1. Design and fabrication of microfluidic devices for networked organoids.**
**a**, A 3D model and **b** photograph of 3D printed master mold for the Grid structure. **c**, Photograph of the molded microfluidic device using PDMS. Scale bars: 2mm. **d**, Dimensions of modeled master model and the fabricated PDMS structures. **e**, Different microfluidic device designs used to generate network configurations on the HD-MEA resulted in different patterns of electrode contact with the PDMS. Electrodes in contact with PDMS exhibited increased signal noise, allowing the contact sites to be identified. Data represent mean ± SD ($n = 3$ fabricated PDMS devices).

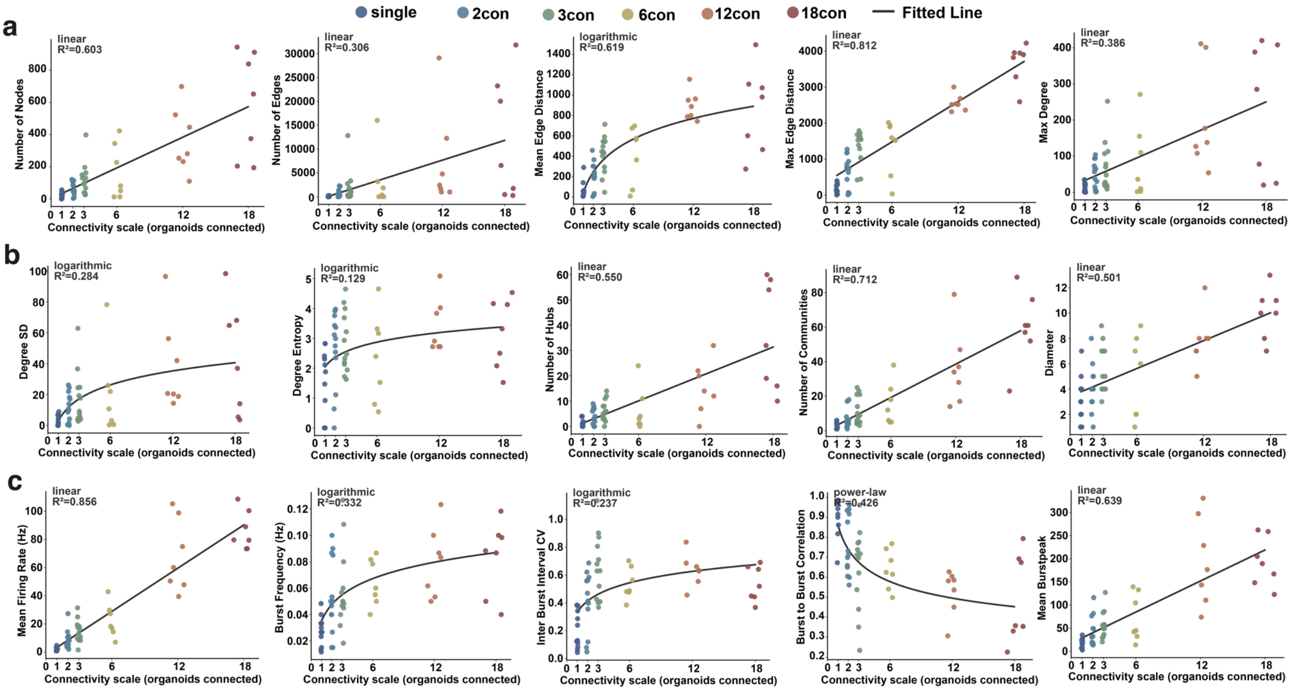



**Figure S2. Scaling relationships between network size and functional properties.**

**a**, The number of nodes, edges, maximum edge distance and degree were best described by linear fits, whereas mean edge distance was best described by a logarithmic fit. **b**, Similarly, connectivity parameter such as the number of hubs, communities and network diameter were best described by linear fits, whereas degree standard deviation and degree entropy were best described by logarithmic fits. **c**, Burst parameters such as mean firing rate and burst peak were best described by linear fits, burst frequency and inter-burst interval coefficient of variation (CV) by logarithmic fits, and burst-to-burst correlation by a power-law fit. ($n = 11$ for single, $n = 13$ for 2 and 3 connected, $n = 7$ for 6, 12 and 18 connected organoids).

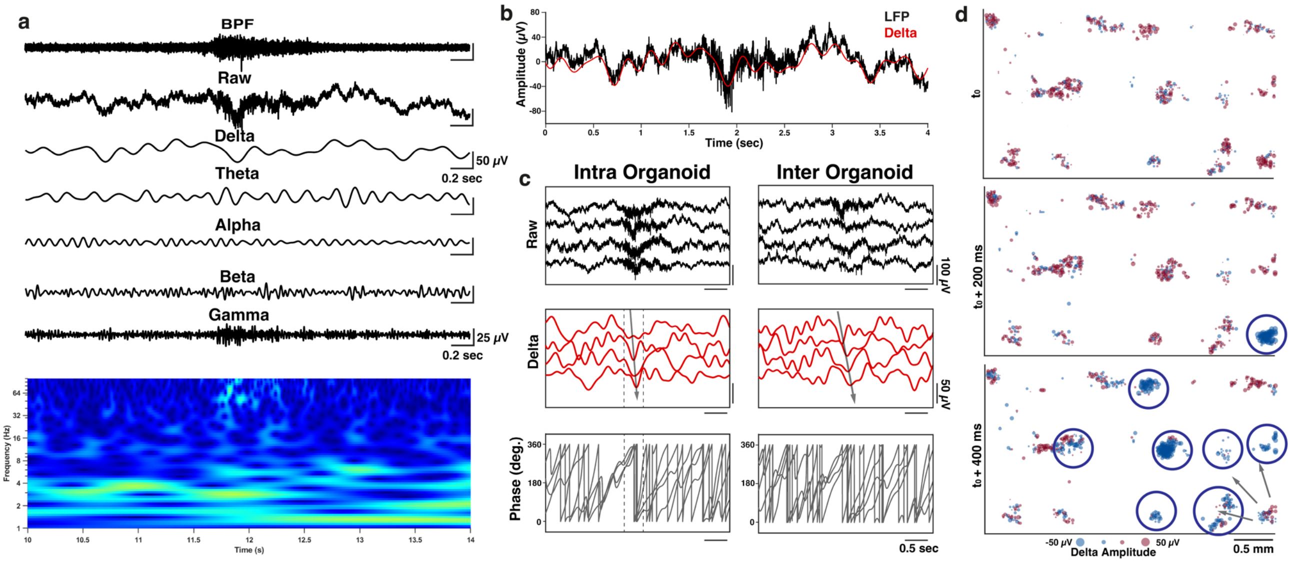



**Figure S3. Travelling waves within and across connected organoids.**

**a**, Representative bandpass-filtered signal and constituent frequency bands of the raw signal and corresponding time frequency plot. **b**, Representative raw signal overlaid with the corresponding delta-frequency component. **c**, Comparison of electrical signals recorded from 4 electrodes within the same organoid (left panel) and between interconnected organoids (right panel), showing rapid propagation of delta-band activity with phase alignment within organoids and slower propagation delays between organoids. **d**, Electrode map showing delta amplitudes at successive time points, illustrating the propagation of delta waves across the entire network.

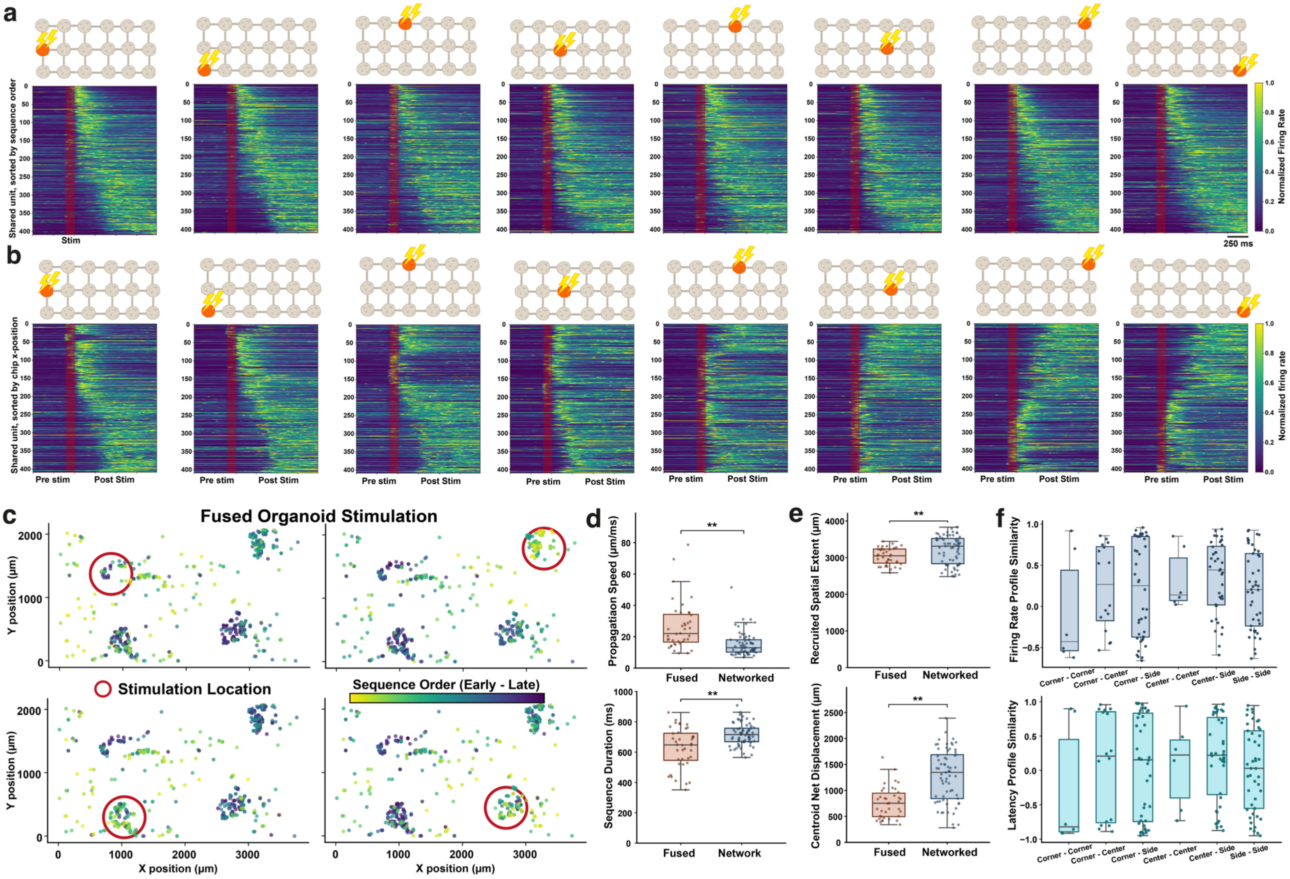


**Figure S4. Stimulation-site-dependent spatial activation sequences.**

**a**, Representative evoked firing rates across different stimulation sites, with units sorted by sequence order revealed similarly structured consistent firing sequences. **b**, The same evoked firing rates with units sorted by their spatial position along the x-axis, revealing distinct activation orders across stimulation sites. **c**, Representative maps of sequence activation order following stimulation of four locations in fused organoids. **d**, Networked organoids displayed slower propagation speeds ($**p = 2.39e\text{-}6$) across the network with longer sequence durations ($**p = 1.95e\text{-}5$). **e**, Networked organoids recruited a larger spatial extend on the chip ($**p = 0.00937$) and had greater net centroid displacement ($**p = 4.45e\text{-}7$) of propagating activities compared to fused organoids. **f**, Firing rate and latency profile similarity comparisons based on the stimulation location in the network (center, side, corner) show lowest similarities in corner vs corner comparisons. Box plots show interquartile range with bars demonstrating 1.5x interquartile range, and the line marks the median. ($n = 4$ tissues per condition; fused: $n = 40$ stim sites; networked: $n = 65$ stim sites), unpaired two-tailed t-test.

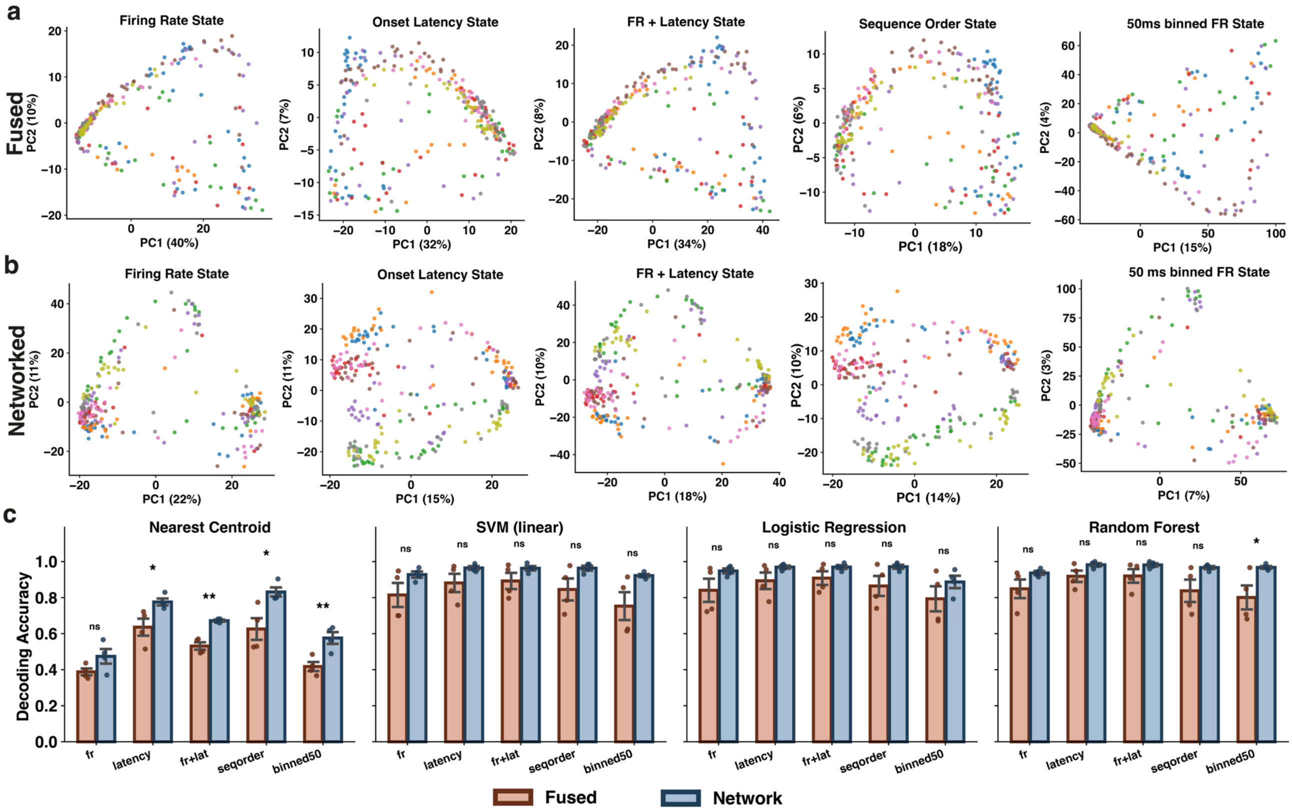



**Figure S5. Evoked activity state spaces and stimulation-site decoding.**

**a**, Representative firing rate, onset latency, combined firing rate and onset latency, sequence order and 50-ms-binned firing rate features projected onto PCA space for fused and **b** networked organoids. Each color represents a different stimulation site. **c**, Decoding accuracy of 9 randomly selected stimulation sites using different response features and classifiers, including nearest-centroid ($*p = 0.0341$, $0.0197$, $**p = 5.6e-4$, $0.00864$), linear support vector machine (SVM), logistic regression and random forest ($*p = 0.0467$), with networked organoids yielding higher decoding accuracy than fused organoids. Data represent mean ± SD ($n = 4$ tissues for fused and networked), unpaired two-tailed t-test.

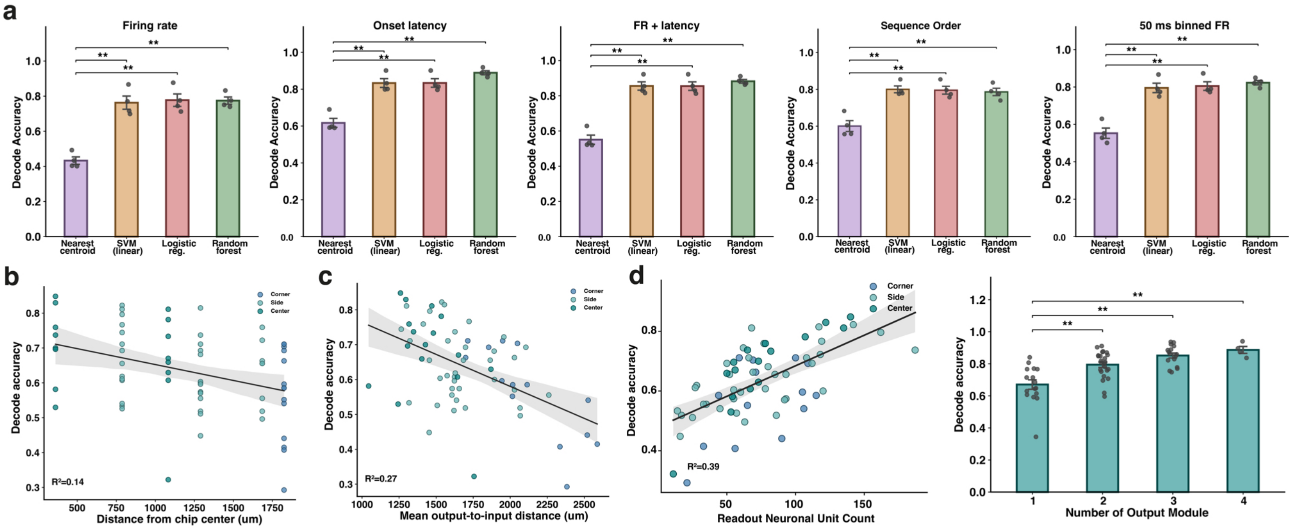



**Figure S6. Spatially distributed representation of stimulation-site information.**

**a**, Stimulation-site decoding accuracy for 9 randomly selected stimulation sites using firing rate (**p = 2.46e-5, 1.6e-5, 1.74e-5), onset latency (**p = 5.89e-5, 5.8e-5, 5.69e-6), FR + latency (**p = 2.3e-6, 2.35e-6, 9.22e-7), Sequence order (**p = 2.33e-4, 2.89e-4, 4.49e-4) and 50ms binned FR (**p = 3.5e-5, 2.34e-5, 1.16e-5) features recorded from a single output module with different response features and classifiers. (n = 4 networked tissues). **b**, Stimulation-site decoding accuracy (random forest, onset latency) as a function of the distance of the output module from the chip center, showed a decreasing trend with increasing distance. **c**, Stimulation-site decoding accuracy (random forest, onset latency) as a function of the mean distance between the output module and the stimulation sites, showed a decreasing trend with increasing distance. **d**, Stimulation-site decoding accuracy (random forest, onset latency) as a function of the number of neuronal units recorded from the output module, showed an increasing trend with unit number. (n = 67 different single output module classification across 4 tissues). **e**, Stimulation-site decoding accuracy (random forest, onset latency) progressively increased with the number of central modules included in the output used for the classification (**p = 3.1e-4, 1.71e-6, 2.8e-4). Data represent mean ± SD (n = 16 different output modules for 1, n = 24 combinations of output modules for 2, n = 16 for 3 and n = 4 for 4 output modules from 4 tissues), one-way ANOVA with Tukey’s multiple-comparison test.

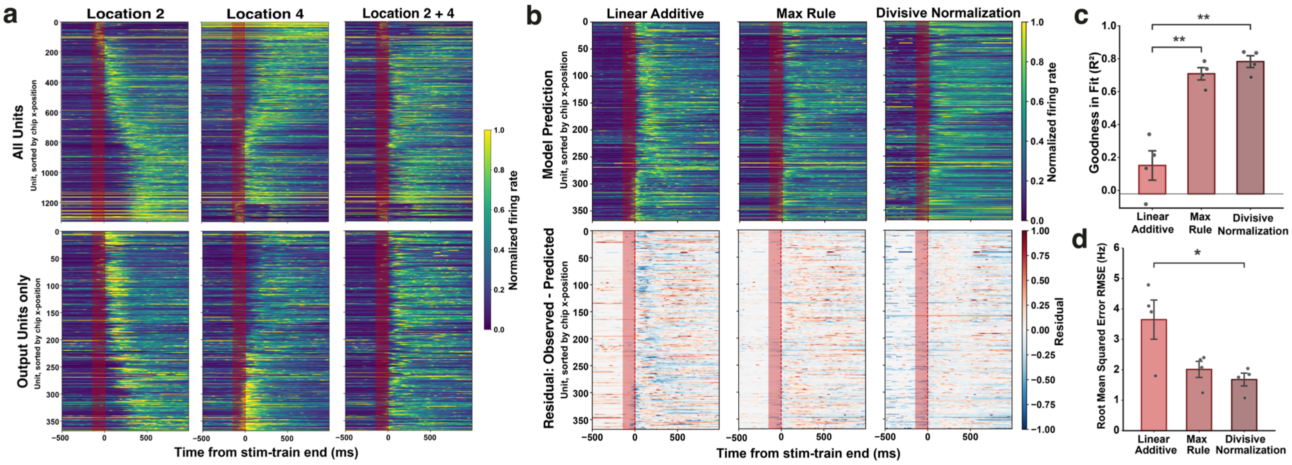



**Figure S7. Model comparison for predicting responses to convergent inputs.**

**a**, Representative firing rate heatmaps for stimulation at two individual locations and their paired stimulation, showing responses across all units of the chip (top) and units of the output organoid only (bottom), with units sorted along the x-axis. **b**, Predicted responses to convergent inputs using linear addition, max rule, and divisive normalization models (top), with corresponding residual heatmaps showing the differences between observed and predicted responses (bottom). **c**, Comparison of three input-integration models, with divisive normalization providing the best fit ($**p = 0.003, 0.0001$). **d**, Root mean squared error (RMSE) across the three models showed lowest prediction error in divisive normalization model ($*p = 0.022$). Data represent mean ± SEM ($n = 4$ networked organoids), one-way ANOVA with Tukey’s multiple-comparison test.
